# On Process and Form - Dynamic Metamorphosis of the Plant Leaf Towards A Constructive Process Morphology

**DOI:** 10.64898/2026.12.11.773463

**Authors:** Christoph J. Hueck, Michael Rahnfeld

**Affiliations:** Akanthos Academy, Zur Uhlandshöhe 10, D-70188 Stuttgart, Germany; Dresden International University (DIU), Freiberger Str. 37, D-01067 Dresden, Germany

**Keywords:** leaf metamorphosis, dynamic morphology, Goethean morphology, leaf ontogeny, heteroblasty, formative tendencies, morphodynamics, morphometrics, W-curve field

## Abstract

Organic forms can be understood as transient manifestations of formative processes rather than as static configurations. Drawing on Goethean morphology and Jochen Bockemühl’s concept of four formative tendencies—stemming, spreading, differentiating, and pointing—we investigate the relationship between individual leaf development and the successive transformation of mature leaf forms along the shoot. Morphometric analyses of mature leaf series across 18 species and 199 ontogenetic leaf states in two species reveal a common directional order of mature leaf transformation, the inverse directionality of the two dimensions of leaf metamorphosis, and the progressive reduction of ontogenetic form transformation along the shoot. The latter two relationships are derived from a common dynamical principle relating similar juvenile forms to an ordered diversity of mature forms. Thus, mature leaf metamorphosis can be understood as a metamorphosis of leaf ontogeny itself. The analytical realization of this principle in a morphodynamic field, termed the W-curve field, integrates size and form transformation. Its empirical evaluation in two species supports a common size-independent dynamical form order. An interactive generative model enables the construction of entire systems of interrelated developmental trajectories. The study thereby establishes a basis for a *constructive process morphology* integrating empirical, analytical, and generative approaches to organic form transformation.

---

“With this model and the key to it, one will be able to invent plants endlessly which, even if they do not actually exist, nevertheless might exist and which are not merely picturesque or poetic visions and illusions but have inner truth and logic.”

— J. W. Goethe, letter to J. G. Herder, 1787

## 1. Introduction

Life manifests itself in dynamically changing forms sustained by intrinsically purposive processes (Nicholson 2013; Nicholson and Dupré 2018; Noble and Noble 2023). How can the nature and interrelationships of these processes be made empirically accessible? A concrete case for investigating this question is provided by the changing shapes of leaves in eudicotyledonous plants, both during their individual development and in their succession along the shoot. The continuous ontogenetic transformation of individual leaves and the discontinuous succession of mature leaf forms along the shoot can be understood as two dimensions of the formative activity of the organism. The present study investigates whether these transformations exhibit systematic regularities and, more specifically, whether leaf development and leaf succession can be understood in terms of a common morphological law.

Our approach builds on a tradition of dynamic plant morphology originating with Johann Wolfgang von Goethe. In his *Metamorphosis of Plants* (1790), Goethe sought to understand the diversity of plant organs as successive transformations of a common morphological principle, expressed through alternating tendencies of expansion and contraction (Kaplan 2001; Dornelas and Dornelas 2005). Agnes Arber (1950) extended this conception of plant metamorphosis by proposing that the leaf itself can be understood as a partial shoot. Subsequent process-oriented approaches to plant morphology investigated transitions between plant structures and their formation through dynamic combinations of developmental processes (Sattler 1992, 1996; Sattler and Rutishauser 1997). Meyen (1973) developed the conception of a nomothetic (law-seeking) morphology concerned with general morphological laws, while Kaplan (2001) reaffirmed comparative plant morphology as an independent discipline investigating fundamental relationships among forms across taxonomic boundaries.

A distinctive epistemological feature of this morphological tradition is its focus on organic form itself. Functional approaches ask what a given form is for, while causal-mechanistic approaches ask how it arises. Both address specific aspects of organic life, yet both generally take the form itself as a given phenomenon. Goethean morphology, by contrast, makes form itself the object of inquiry (Hueck 2027). However, it apprehends organic forms not as fixed configurations but as moments within a formative movement. Its primary object of inquiry is thus the dynamics of form itself, through which individual forms become intelligible both in their morphological particularity and in their relations to one another.

Mathematical and computational approaches have extended the possibilities of morphological investigation from description to reconstruction and generation, from D’Arcy Thompson’s (1917) geometrical transformations to the algorithmic models of plant development introduced by Lindenmayer and Prusinkiewicz (Prusinkiewicz and Lindenmayer 1990; Prusinkiewicz 2004). Recent morphometric studies have characterized ontogenetic and heteroblastic patterns of leaf shape variation (Chitwood et al. 2016, 2024; Bryson et al. 2020; Percival et al. 2024), while computational models have demonstrated how diverse leaf shapes can emerge from common developmental processes (Runions et al. 2017; Kierzkowski et al. 2019).

The dynamics of leaf form have also been investigated at the genetic, molecular, and cellular levels. Studies have identified genetic regulators of leaf shape variation in an ontogenetic and heteroblastic context (Chitwood et al. 2014), elucidated the contributions of general and localized growth processes to leaf shape (Kierzkowski et al. 2019), identified common growth dynamics across successive leaves (Oughou et al. 2023), and investigated the age-dependent molecular coordination of leaf and shoot development (Wu et al. 2009; Poethig 2013; Li et al. 2024a, 2024b). The identification of general laws of leaf transformation may complement these investigations by providing a morphological basis for new experimental hypotheses.

Beyond its heuristic significance for experimental biology, the investigation of morphological lawfulness raises two fundamental questions that have been addressed from different perspectives in theoretical morphology (Webster and Goodwin 1982, 1996; Brady 1987; Sattler 1992, 2018; Minelli 2020, 2021). The first is epistemological: can morphological inquiry, while grounded in empirical observation, advance beyond the description of organic form transformations towards a constructive understanding in which particular morphological relationships are derived from common principles? The second is ontological: does the lawfulness apprehended in this way merely express a principle of conceptual ordering, or does it express a formative principle operative in nature itself?

A concrete starting point for addressing these questions is the relationship between leaf ontogeny and leaf succession. Wretschko (1864) and Troll (1939) described similarities between successive mature leaf forms and developmental stages of individual leaves (cf. Schilperoord 2002). Bockemühl (1982a, 1982b, 1982c) developed these observations into a conception of leaf metamorphosis based on four formative tendencies whose relative predominance changes in characteristic, overlapping sequences.^1^ He characterized the relationship between individual leaf development and mature leaf metamorphosis as a *Gegenläufigkeit der Bildebewegungen* — an inverse relationship between the directions in which the formative activities unfold. The present study investigates these relationships quantitatively, seeks to derive them from a common dynamical principle, and explores the empirical adequacy and generative potential of their analytical reconstruction. On this basis, it examines the prospects for a *constructive process morphology* and its epistemological and ontological implications.

## 2. Bockemühl’s Concept of Dynamic Leaf Metamorphosis

### 2.1. The Four Formative Tendencies

Bockemühl’s approach to leaf morphology focuses on the transformation of form. In his studies of leaf metamorphosis in eudicotyledonous flowering plants, Bockemühl (1982a, 1982b, 1982c) distinguished four formative tendencies: *stemming* (St), the elongation of the basal region of the leaf and its formation into a petiole; *spreading* (Sp), the areal expansion of the leaf; *differentiating* (Df), the articulation of the leaf through the multiplication of directional outgrowths; and *pointing* (Pt), the formation and directional outgrowth of a tip (Fig. 1).

**Fig. 1.**
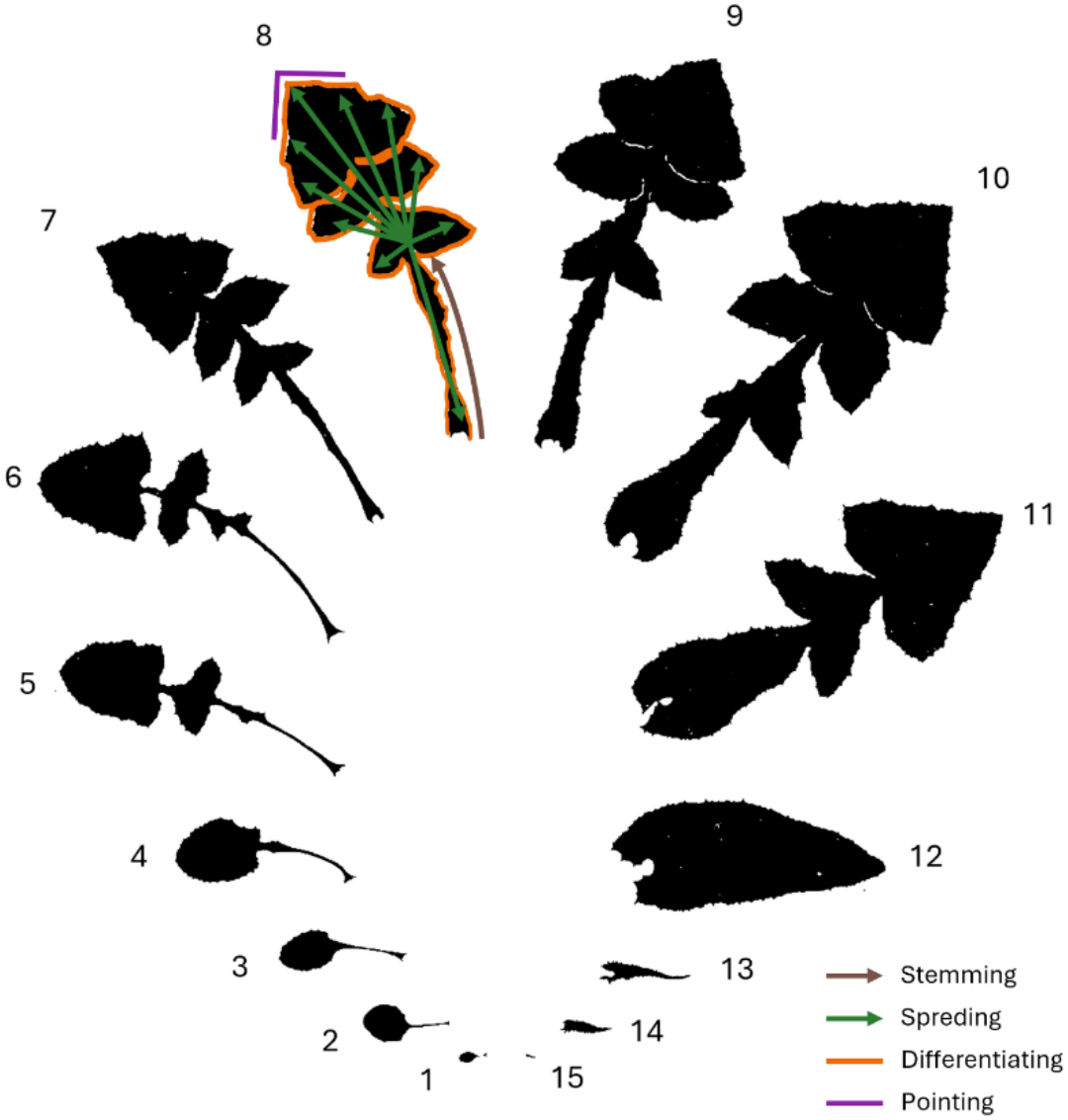
Series of mature leaves along the shoot of *Sonchus oleraceus* (Asteraceae), proceeding clockwise from bottom left (1) to bottom right (15) (from Bockemühl 1982c, p. 13). The four formative tendencies are illustrated in leaf no. 8: stemming (brown), spreading (green), differentiating (orange), and pointing (purple).

Bockemühl distinguished these formative tendencies from morphological elements such as the petiole, blade, and tip. Whereas these elements can be identified in an individual leaf, the formative tendencies become apparent in the transition from one leaf form to another (Bockemühl 1982b, p. 18-19). Individual leaf forms can thus be described as momentary expressions of the four formative tendencies acting in different proportions.

For quantitative analysis, we assign morphometric parameters to the four formative tendencies (see Materials and Methods). These parameters provide operational measures of the morphological manifestations of formative processes.

Stemming and spreading characterize the spatial extension of the leaf, while differentiating and pointing characterize the articulation of its shape. We combine them into two complementary components, *Size* (S) and *Form* (F), calculated from normalized morphometric values:

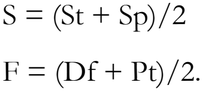

This distinction allows us to investigate how the relative proportions of Size and Form changes during leaf metamorphosis.

### 2.2. The Inverse Relationship between Leaf Ontogeny and Mature Leaf Metamorphosis

Bockemühl observed a characteristic, overlapping sequence of the four formative tendencies in mature leaf metamorphosis across different plant species. Stemming and spreading generally predominate in the lower leaves, spreading and differentiating in the middle leaves, and pointing in the upper leaves approaching the flower (cf. Fig. 1). The initially rounded leaf forms become larger and increasingly differentiated before giving way to progressively smaller, less differentiated, and more pointed forms.

During individual leaf development, Bockemühl observed an approximately inverse sequence. Leaves begin as small, relatively pointed forms, subsequently differentiate their margins, expand their blades, and develop an elongated petiole:

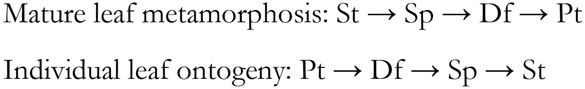

This inverse relationship corresponds to an overall shift from Size to Form dominance along the mature leaf series and from Form to Size dominance during individual leaf development.

The two sequences are developmentally interrelated. The extent and course of individual leaf development vary with nodal position. While the lower and middle leaves depart markedly from their initial, relatively pointed and undifferentiated forms, the upper leaves increasingly retain the morphological character of their juvenile forms.

Bockemühl integrated these relationships in a synoptic geometric arrangement of the developing and mature leaves of a plant (Fig. 2).

**Fig. 2.**
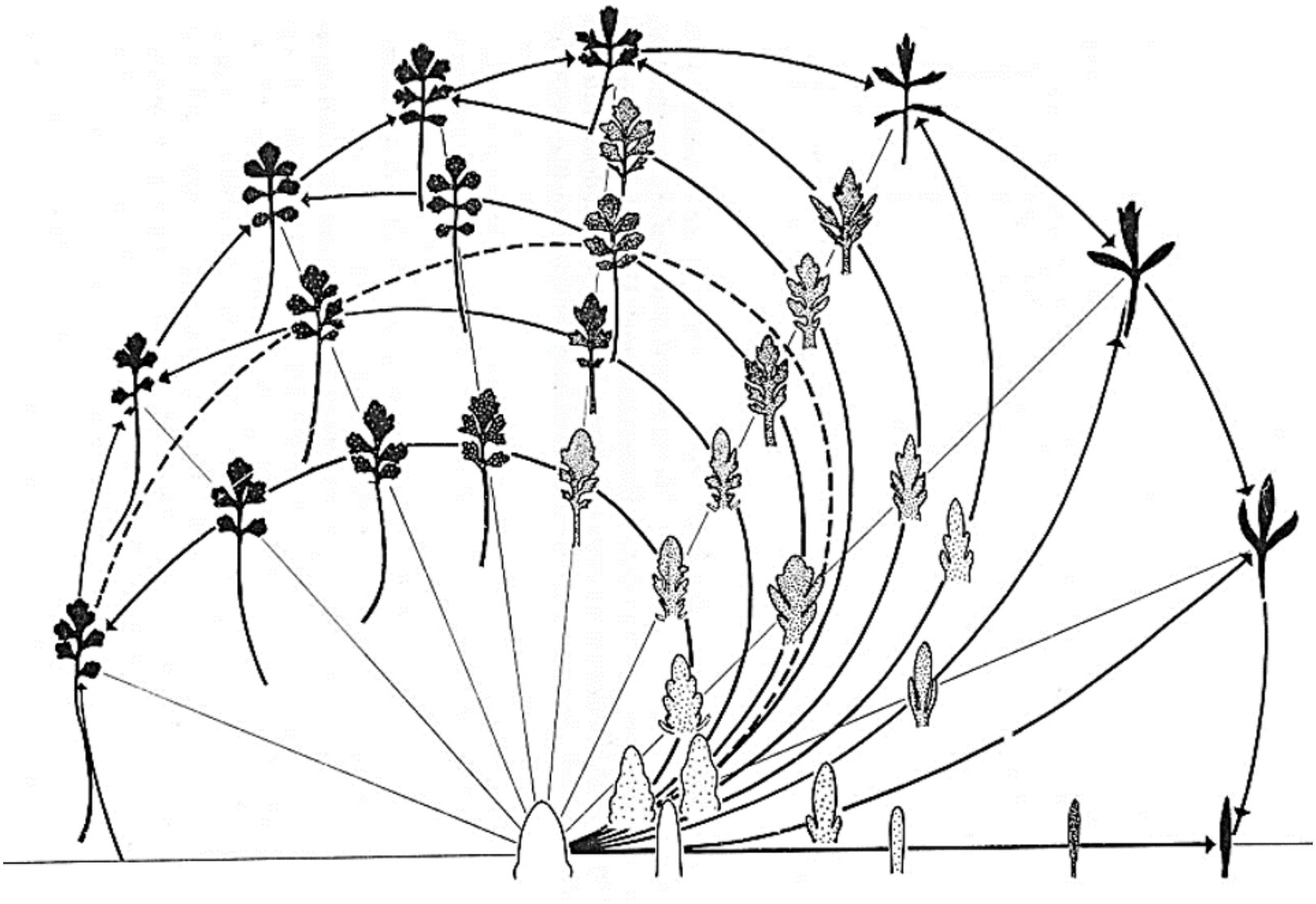
Bockemühl’s synoptic representation of leaf metamorphosis in *Lepidium sativum* (Bockemühl 1982a, p. 40). The ontogenetic trajectories extend counter-clockwise from a common region near the center toward their respective mature forms, while the succession of mature leaves proceeds clockwise along the outer circle. Radial lines connect leaf forms with approximately similar proportions of the four formative tendencies (Bockemühl 1982b). The dashed spiral connects leaf forms at a particular stage of the plant’s development. Note that the leftmost leaf does not correspond to the lowest leaf of the shoot series.

Individual leaf forms thus can be seen as moments within a comprehensive order of form transformation (cf. Brady 1987). Bockemühl’s geometric arrangement suggests that this order may be represented as a continuous morphodynamic field relating individual leaf development to mature leaf metamorphosis.

While Bockemühl and others extensively documented mature leaf metamorphosis across species, Bockemühl investigated the relationship to individual leaf development in detail only for two species, *Lepidium sativum* and *Lapsana communis*. To our knowledge, no further comparable developmental series are available from this tradition.

### 2.3. Research Questions

The present study addresses four questions arising from Bockemühl’s conception:

1. Are the four formative tendencies sufficient to characterize and reconstruct the essential morphological transformations of leaves during individual development and in their succession along the shoot?
2. Can the inverse relationship between individual leaf ontogeny and mature leaf metamorphosis be demonstrated quantitatively?
3. Can the morphodynamic field suggested by Bockemühl’s geometric representation be constructed analytically from elementary morphological principles?
4. To what extent does the resulting field account for empirically observed leaf forms and their developmental trajectories?

We address these questions through morphometric analysis, analytical construction, empirical evaluation, and generative implementation of a common morphodynamic field.

## 3. Morphometric Analysis

To investigate the morphological relationships described by Bockemühl quantitatively, we developed morphometric parameters corresponding to the four formative tendencies and applied them to mature leaf series and developmental sequences of individual leaves (see Materials and Methods).

### 3.1. Mature Leaf Series

Figure 3 presents mature leaf series from 14 species representing six plant families.

**Fig. 3.**
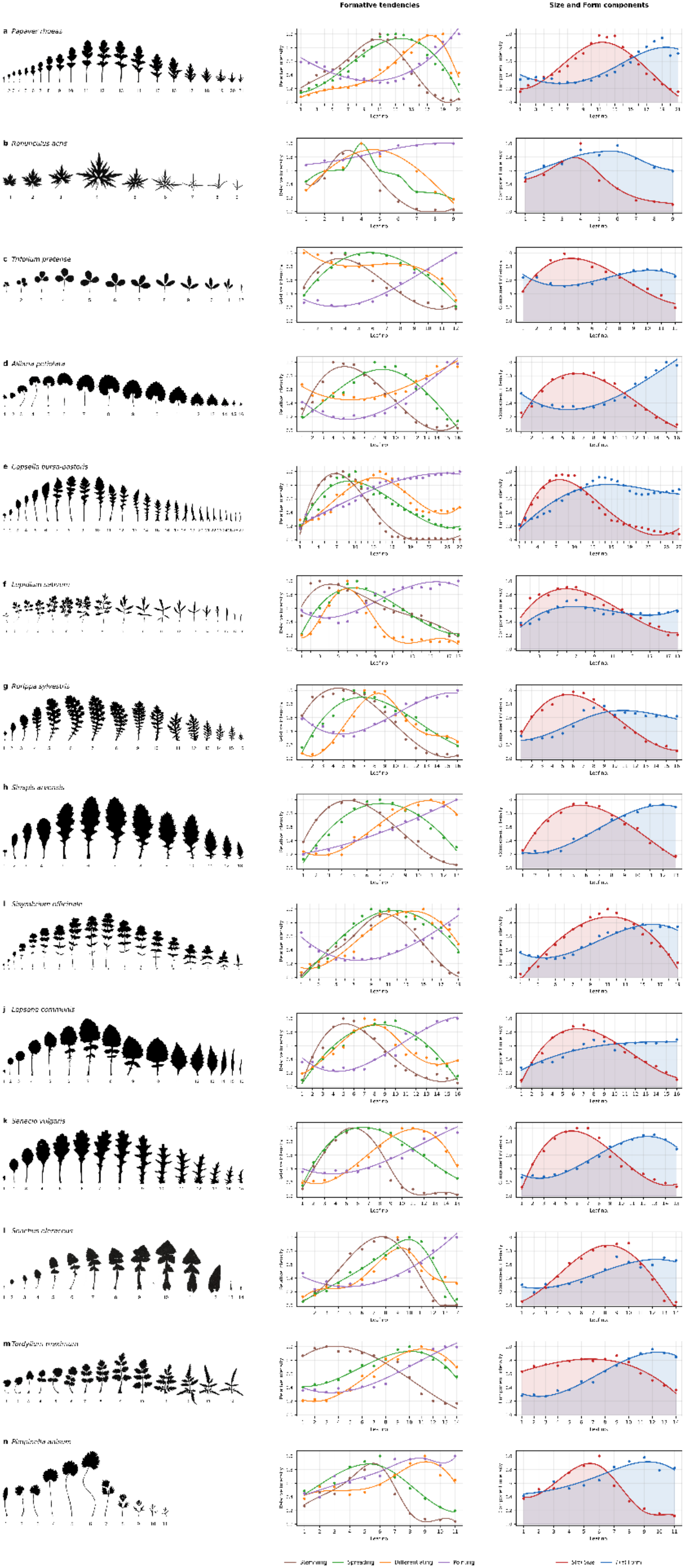
Quantitative analysis of mature leaf metamorphosis in 14 species representing six plant families. (a) *Papaver rhoeas* (Papaveraceae); (b) *Ranunculus acris* (Ranunculaceae); (c) *Trifolium pratense* (Fabaceae); (d) *Alliaria petiolata*, (e) *Capsella bursa-pastoris*, (f) *Lepidium sativum*, (g) *Rorippa sylvestris*, (h) *Sinapis arvensis*, (i) *Sisymbrium officinale* (Brassicaceae); (j) *Lapsana communis*, (k) *Senecio vulgaris*, (l) *Sonchus oleraceus* (Asteraceae); (m) *Tordylium maximum*, (n) *Pimpinella anisum* (Apiaceae). Left column: sequences of mature leaf forms, shown at uniform scale within each series and numbered from base to apex. Middle column: quantitative profiles of the four formative tendencies, Stemming (brown), Spreading (green), Differentiating (orange), and Pointing (purple). Stemming is measured as petiole length along its curved axis, Spreading as the square root of the total projected leaf area (including the petiole), Differentiating as multiscale contour differentiation on geometrically standardized outlines (see Materials and Methods), and Pointing on the basis of the local apical angle (see Materials and Methods). Each tendency is normalized to its maximum within the respective leaf series. Right column: Size (red) and Form (blue) components, calculated as described in Section 2.1. Points represent individual leaf measurements; continuous curves represent separately fitted spline profiles. For sources of leaf silhouettes see Materials and Methods, 9.1.

Despite considerable interspecific variation in leaf morphology, the series exhibit a characteristic, overlapping sequence of the four formative tendencies. Stemming is generally most strongly expressed in the basal region of the shoot, spreading and differentiating in intermediate regions, and pointing toward the apex. Accordingly, Size generally predominates in the lower region of the shoot, while Form becomes increasingly predominant toward the flower. The position and gradualness of this transition vary among species.

To characterize the common pattern across the 14 species, we calculated the mean profiles of the four formative tendencies along the normalized leaf series (Fig. 4a). Their sequential order was quantified by the centroids of the individual tendency profiles, which characterize their overall positions within the sequence (Fig. 4b).

**Fig. 4.**
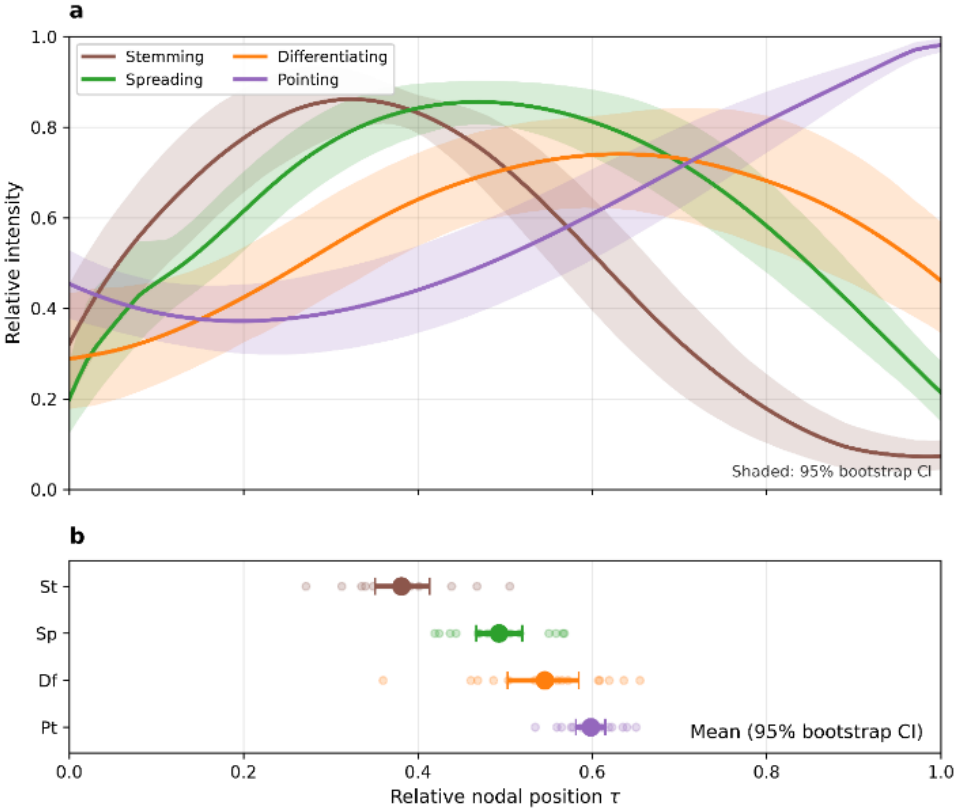
Common pattern of mature leaf metamorphosis across 14 species. (a) Mean profiles of the four formative tendencies along the normalized nodal sequence (*τ* = 0: basal leaf; *τ* = 1: apical leaf). Each tendency was normalized to its maximum within the respective leaf series, and all species were weighted equally. Continuous curves represent smoothed mean profiles; shaded areas indicate pointwise 95% bootstrap confidence intervals. (b) Mean centroids of the four formative tendencies with 95% bootstrap confidence intervals.

Stemming, spreading, and differentiating reach their mean maxima successively, whereas pointing initially decreases before increasing toward the apex. The mean centroids (St: 0.381; Sp: 0.493; Df: 0.545; Pt: 0.597) quantitatively corroborate the sequential order described by Bockemühl. The complete order St → Sp → Df → Pt is retained in 99.2% of 20,000 species-level bootstrap resamples. Both centroids associated with Size precede those associated with Form, supporting the overall directional shift from Size to Form dominance.

These morphologically and systematically diverse leaf series thus share a common directional order of form transformation.

### 3.2. Ontogenetic Leaf Development

To investigate the inverse relationship between the two dimensions of leaf metamorphosis, we analyzed three ontogenetic series documented by Bockemühl, comprising 199 developmental states of 31 leaves of *Lepidium sativum* and *Lapsana communis*. The following detailed presentation focuses on *L. sativum* (102 developmental states at eleven nodes; cf. Fig. 2; Bockemühl 1982a). An additional size-calibrated series of *L. communis* (52 developmental states at ten nodes; Bockemühl 1982b) was used for comparative centroid analysis and empirical evaluation of the W-curve field (Section 5). A second series of *L. communis* (45 developmental states at ten nodes; Bockemühl 1996, p. 42), for which size calibration was unavailable, was included in the size-independent Fourier analysis, which encompassed all three series.

Figure 5 compares the ontogenetic development of the leaf at node K1 with the succession of mature leaf forms of the same *L. sativum* plant.

**Fig. 5.**
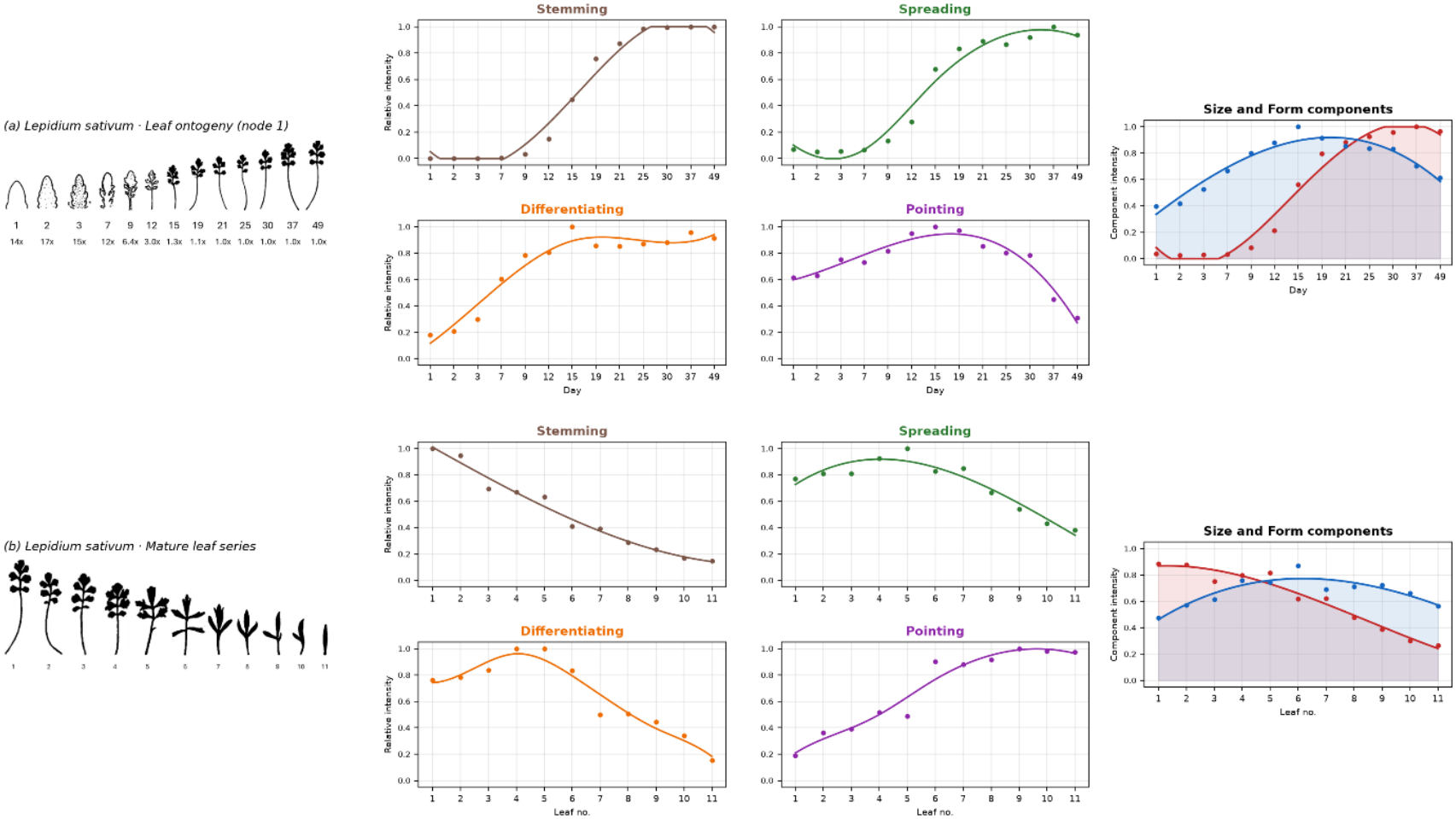
Leaf ontogeny and mature leaf metamorphosis in *Lepidium sativum*. (a) Ontogenetic development of the leaf at node K1, from the earliest documented developmental stage (day 1) to the mature form (day 49). The numbers below the leaf silhouettes indicate the developmental age in days and the magnification factors relative to the original scale (1.0×). For better comparison with the mature leaf series, developmental stages are plotted at equal horizontal intervals, irrespective of the actual time elapsed between observations. (b) Succession of mature leaf forms at nodes K1–K11 of the same plant, shown at a common scale. From left to right: leaf silhouettes, quantitative profiles of the four formative tendencies, and trajectories of the Size (red) and Form (blue) components. Morphometric values were normalized to the maximum of each formative tendency within the respective series. Points represent individual measurements; continuous curves represent fitted profiles. Shaded areas in the right-hand panels visualize the changing contributions of Size and Form. Leaf silhouettes from Bockemühl (1982a).

Stemming and spreading increase during individual leaf development but decrease along most of the mature leaf series, whereas pointing exhibits a broadly opposite course. Differentiating increases relatively early during ontogeny but decreases along most of the mature leaf series. Accordingly, the developing leaf exhibits a transition from Form to Size dominance, while the mature leaf series exhibits the reverse transition.

Figure 6 presents all eleven ontogenetic developmental series. Within-leaf normalization of the four formative tendencies allows their temporal sequence to be compared, while whole-plant normalization allows comparison of the relative expression of Size and Form across nodes.

**Fig. 6.**
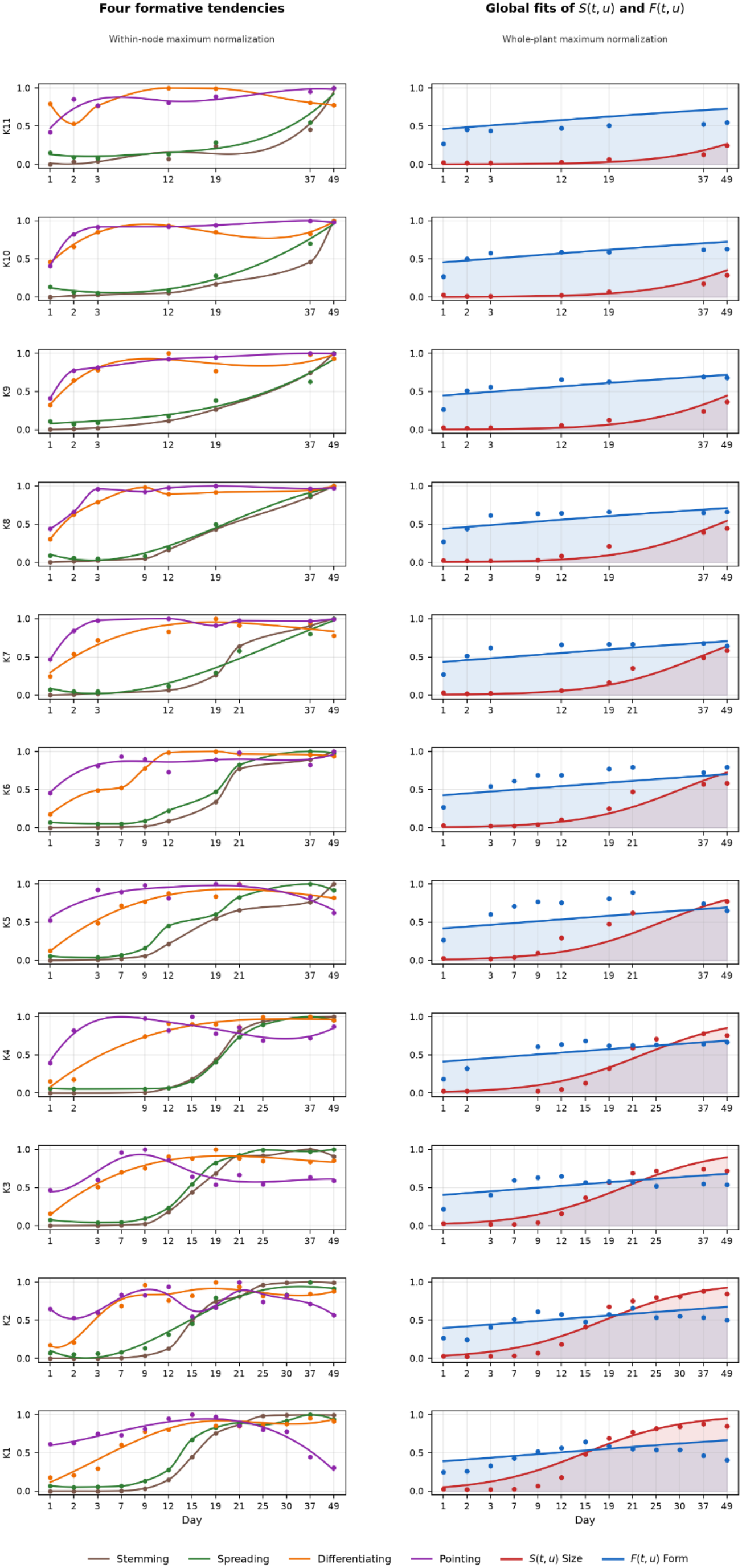
Ontogenetic leaf development at eleven successive nodes of *Lepidium sativum*. Quantitative analysis of 102 developmental stages from day 1 to day 49 at nodes K1–K11. Left panels: trajectories of the four formative tendencies, normalized to their respective maxima within each ontogenetic series. Right panels: trajectories of the Size (red) and Form (blue) components, based on the normalization of each formative tendency to its maximum across all nodes and developmental stages. Points represent individual measurements; continuous curves represent fitted profiles.

The ontogenetic trajectories of individual leaves exhibit a characteristic, overlapping sequence of the four formative tendencies. Pointing is strongly expressed during the early developmental stages, followed by differentiating. Spreading and stemming become increasingly prominent during the later stages of development.

The extent of these transformations progressively decreases toward the apex. While the lower leaves undergo a pronounced shift from Form to Size dominance, Form remains predominant throughout the development of the uppermost leaves. Their mature forms consequently remain morphologically closer to their juvenile forms.

To quantify the temporal order of the four formative tendencies, we calculated their centroids using successive developmental stages (Fig. 7).

**Fig. 7.**
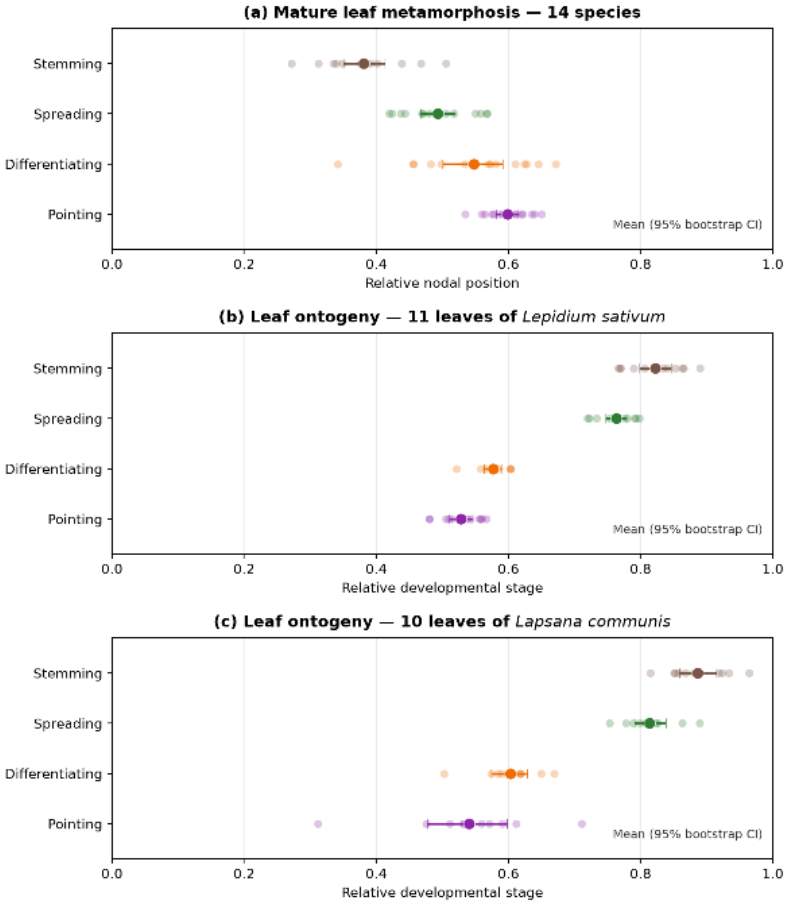
Comparison of the centroids of the four formative tendencies in mature leaf metamorphosis and leaf ontogeny. (a) Mean centroids across the mature leaf series of 14 species (reproduced from Fig. 4b). (b, c) Mean centroids across the ontogenetic developmental series of eleven leaves of *Lepidium sativum* and ten leaves of *Lapsana communis*, respectively. Error bars indicate 95% bootstrap confidence intervals based on resampling species (a) and individual leaf trajectories (b, c). Faint points represent individual species (a) and individual leaves (b, c). Ontogenetic centroids were calculated using equally spaced developmental stages. The underlying developmental profiles are presented in Fig. 6 for *L. sativum* and in Supplementary Fig. S2 for *L. communis*.

The mean ontogenetic centroids in *L. sativum* (Pt: 0.529; Df: 0.577; Sp: 0.763; St: 0.822) exhibit the reverse sequence of that found in mature leaf metamorphosis: Pt → Df → Sp → St. Analysis of the size-calibrated ontogenetic series of *L. communis* yielded the same mean centroid order (Pt: 0.541; Df: 0.603; Sp: 0.814; St: 0.887). At the level of individual leaves, the complete inverse centroid order occurred at 10 of 11 nodes in *L. sativum* and at 8 of 10 nodes in *L. communis* (18 of 21 nodes overall).

Bootstrap resampling over leaves reproduced the complete inverse order of the mean centroids in 99.99% and 97.11% of resamples, respectively.^2^

These results quantitatively corroborate Bockemühl’s observations and establish the progressive reduction of ontogenetic form transformation along the shoot.

### 3.3. Leaf Metamorphosis in Relation to Flowering

To investigate whether the directional shift from Size to Form is associated with the transition from vegetative to reproductive phase, we compared mature leaf series from two successive growing seasons in three species of biennial plants (Fig. 8).

**Fig. 8.**
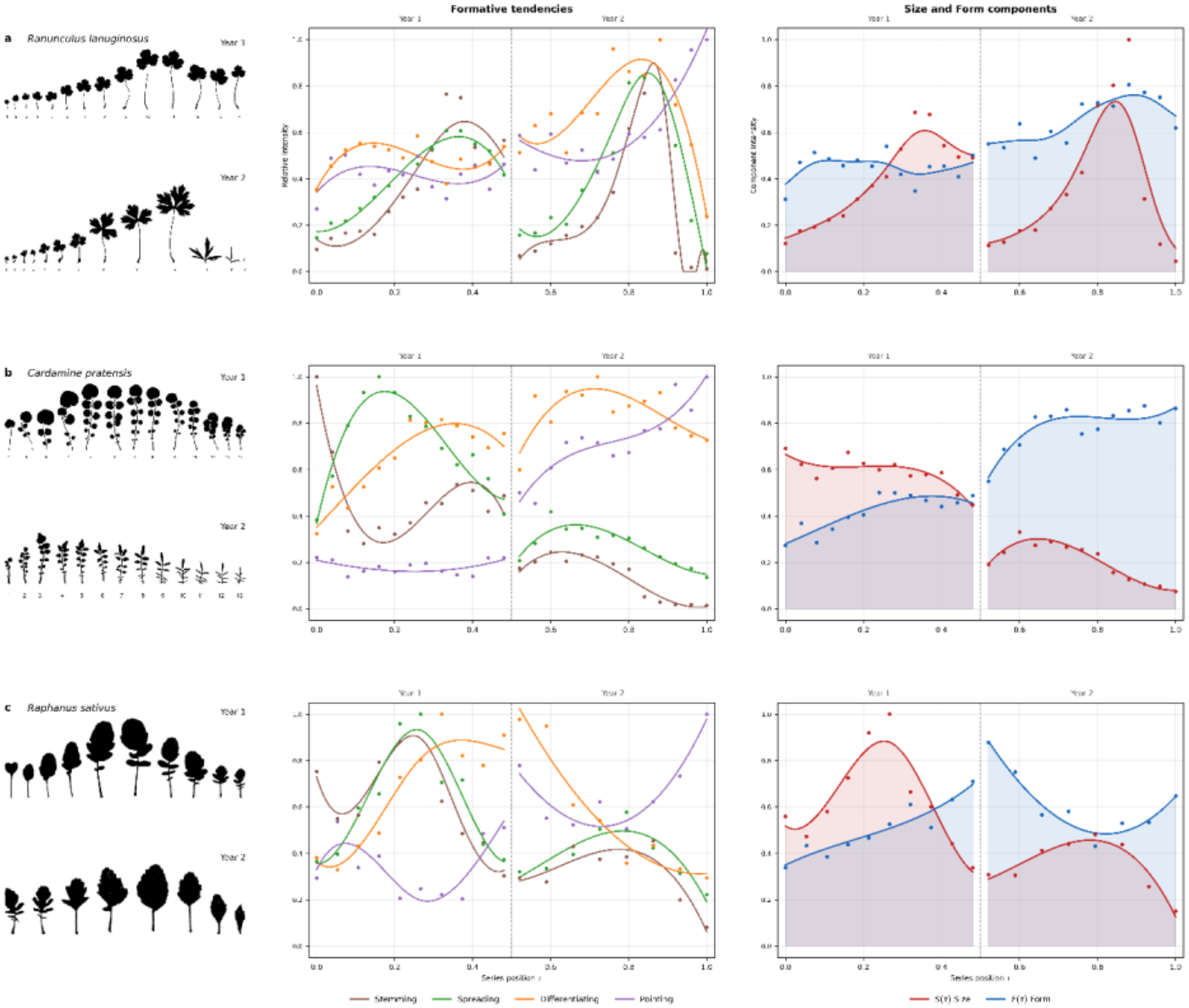
Leaf metamorphosis during two successive growing seasons. (a) *Ranunculus lanuginosus*; (b) *Cardamine pratensis*; (c) *Raphanus sativus*. Left panels: sequences of mature leaf forms during the first and second growing seasons. Middle panels: quantitative profiles of the four formative tendencies. Right panels: trajectories of the Size (red) and Form (blue) components. Each formative tendency was normalized to its maximum across both growing seasons of the respective species. Nodal position was normalized separately for each growing season, with the two sequences displayed in the left and right halves of the horizontal axis, respectively. Dashed vertical lines separate the two growing seasons. Points represent individual leaf measurements; continuous curves represent separately fitted profiles.

In *R. lanuginosus*, Size increases during most of the first growing season and remains predominant toward its end. During the second season, Size initially increases again before decreasing sharply, while Form becomes strongly predominant toward the flower.

In *C. pratensis*, Size predominates during most of the first growing season, whereas Form becomes increasingly prominent toward its end. During the second season, Form predominates throughout, while Size remains comparatively low and decreases further toward the flower.

In *R. sativus*, Size increases through the middle of the first growing season and then decreases, while Form exceeds Size toward its end. During the second season, Form exceeds Size at the beginning and again toward the flower, and the two components approach one another through the middle of the series.

In all three species, Form dominance is particularly pronounced during the reproductive growing season, suggesting that the directional shift from Size to Form is associated with the transition from vegetative to reproductive development.

### 3.4. Environmental Modulation of Leaf Metamorphosis

To investigate how environmental conditions modify the sequential order and relative expression of the formative tendencies, we analyzed four mature leaf series of *Mycelis muralis* grown under different combinations of light and nutrient availability (Bockemühl 1996, p. 92). Common normalization across all four series allows their relative expression to be compared (Fig. 9).

**Fig. 9.**
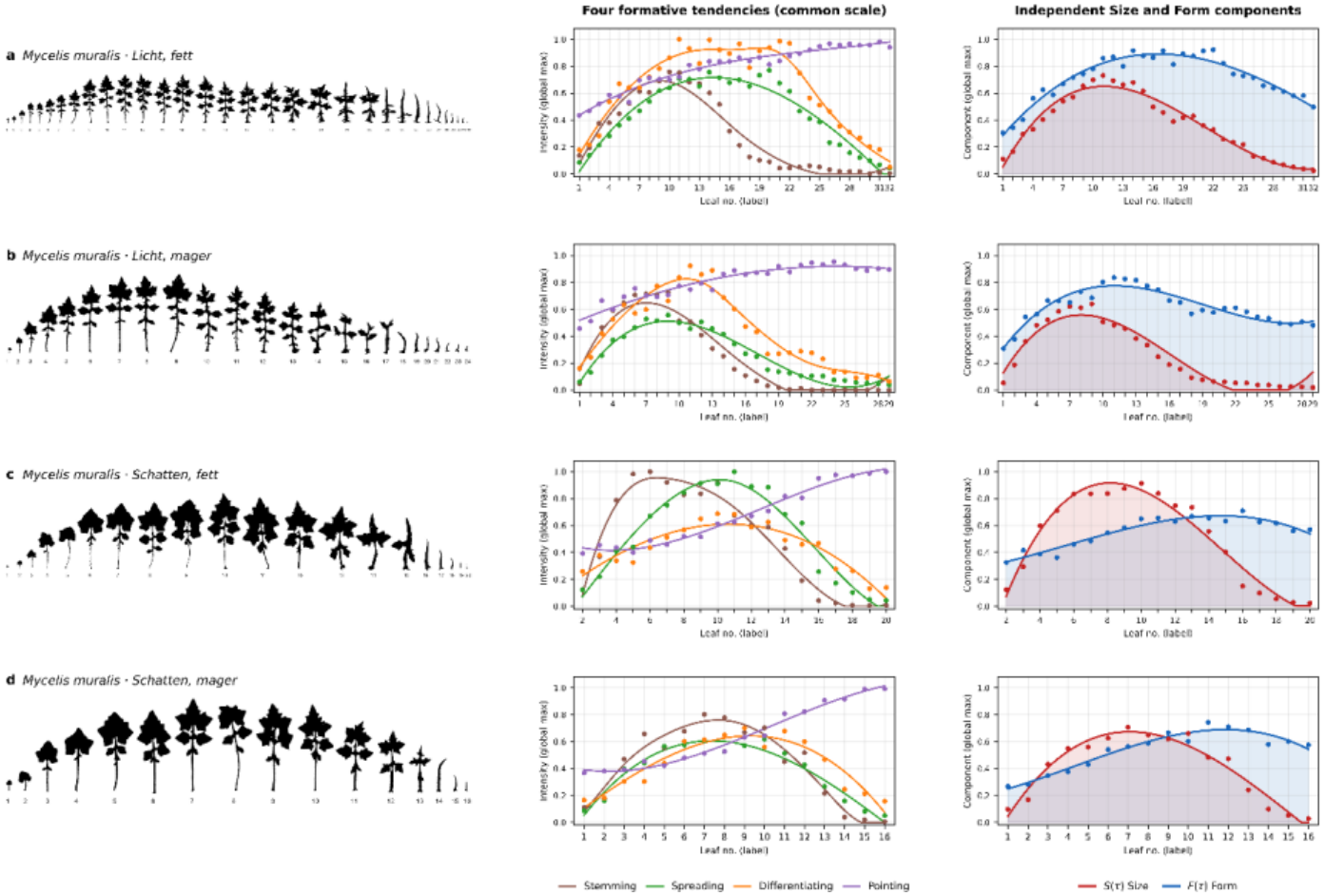
Leaf metamorphosis in *Mycelis muralis* under four different growth conditions. (a) Light, nutrient-rich; (b) light, nutrient-poor; (c) shade, nutrient-rich; (d) shade, nutrient-poor. Left panels: sequences of mature leaf forms. Middle panels: quantitative profiles of the four formative tendencies. Right panels: trajectories of the Size (red) and Form (blue) components. All four leaf series were calibrated to a common geometric scale, preserving their relative differences in leaf size. Each formative tendency was subsequently normalized to its maximum across all four series (see Materials and Methods). Points represent individual leaf measurements; continuous curves represent fitted profiles.

In all four leaf series, the centroids of the formative tendencies follow the same sequential order (St → Sp → Df → Pt), with spreading and differentiating remaining closely associated (Supplementary Results S1.6).

Under shaded conditions, stemming and spreading are more strongly expressed, whereas differentiating is particularly prominent under nutrient-rich light conditions. Pointing increases toward the apex under all four conditions, but its increase occurs at later relative positions under shade.

Accordingly, Form predominates throughout most of the leaf series under light conditions, while Size predominates over a substantial portion of the shaded leaf series before Form becomes dominant toward the apex.

Figure 10a–d directly compares the profiles of the four formative tendencies across the four growth conditions. To quantify the overall expression of Size and Form throughout each leaf series, we calculated the integrals of their respective profiles over normalized nodal position (Fig. 10e).

**Fig. 10.**
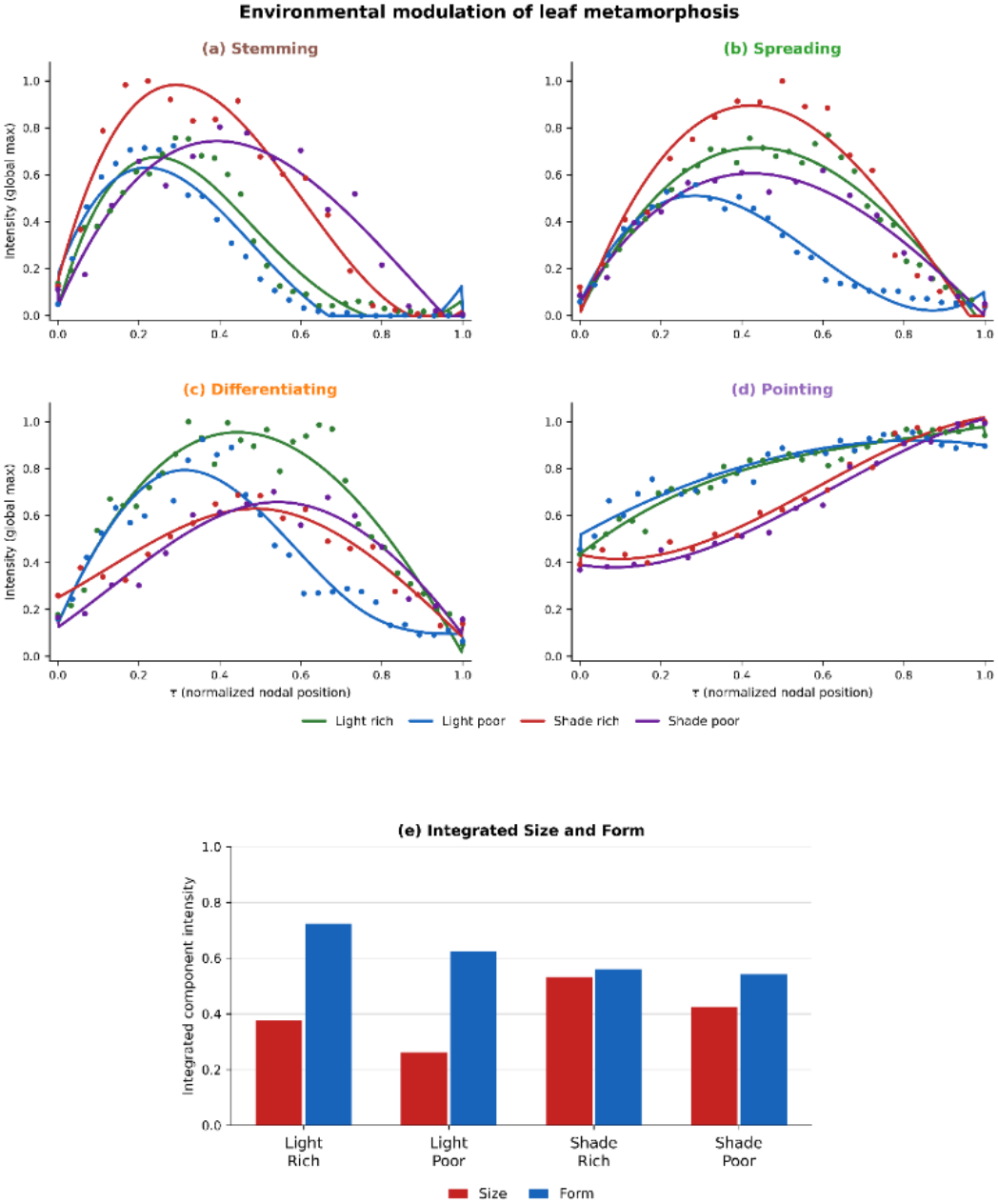
Environmental modulation of leaf metamorphosis in *Mycelis muralis* under four growth conditions. (a)–(d) Profiles of the four formative tendencies along normalized nodal position *τ* with common normalization across all four leaf series. (e) Integrals of the Size (red) and Form (blue) components over *τ* for each combination of light and nutrient availability, following geometric scale adjustment (see Fig. 9 and Materials and Methods).

Under both nutrient-rich and nutrient-poor conditions, the integrated expression of Size is higher and that of Form lower in the shaded leaf series than in the corresponding series grown in light. Thus, the pronounced predominance of Form under light conditions gives way to a more balanced expression of Size and Form under shade. Higher nutrient availability is associated with a stronger expression of both Size and Form under both light and shade conditions. Thus, while light and shade primarily modulate the balance between Size and Form, nutrient availability appears to modulate their overall intensity.

Although the dataset comprises only one leaf series per growth condition, these observations suggest that environmental conditions can substantially modify the relative expression and distribution of the formative tendencies while preserving the overall directional organization of leaf metamorphosis.^3^

## 4. Analytical Construction of the W-Curve Field

We now investigate whether the observed morphodynamic relationships can be derived from a common principle and integrated within a coherent mathematical framework. We summarize the morphological foundations of this principle, derive the inverse directionality and the progressive reduction of ontogenetic form transformation from an elementary morphological relationship, and develop an analytical realization of this principle in the form of a common morphodynamic field.

### 4.1. Morphological Foundations

The derivation of a common dynamical principle of leaf metamorphosis and its analytical realization are based on four morphological relationships established in the preceding sections:

1. Leaf form transformation can be characterized by the changing constellation of four formative tendencies: stemming, spreading, differentiating, and pointing.
2. Mature leaf succession exhibits a characteristic directional order, with an overall shift from Size to Form dominance.
3. The formative tendencies unfold in opposite overall sequential orders in individual leaf development and mature leaf succession.
4. The extent of ontogenetic form transformation decreases toward the apex of the shoot, where mature leaf forms remain increasingly similar to their juvenile forms.

Bockemühl’s observation of corresponding form states at different developmental stages of different leaves (Fig. 2) further suggests that both dimensions of leaf metamorphosis unfold within a common form order.

### 4.2. The Common Dynamical Principle of Leaf Metamorphosis

The inverse overall directionality of leaf ontogeny and leaf succession and the progressive reduction of ontogenetic form transformation along the shoot can be derived from an elementary morphological relationship: the approximate identity of juvenile form states and the ordered diversity of mature form states within a common form order (Fig. 11).

**Fig. 11.**
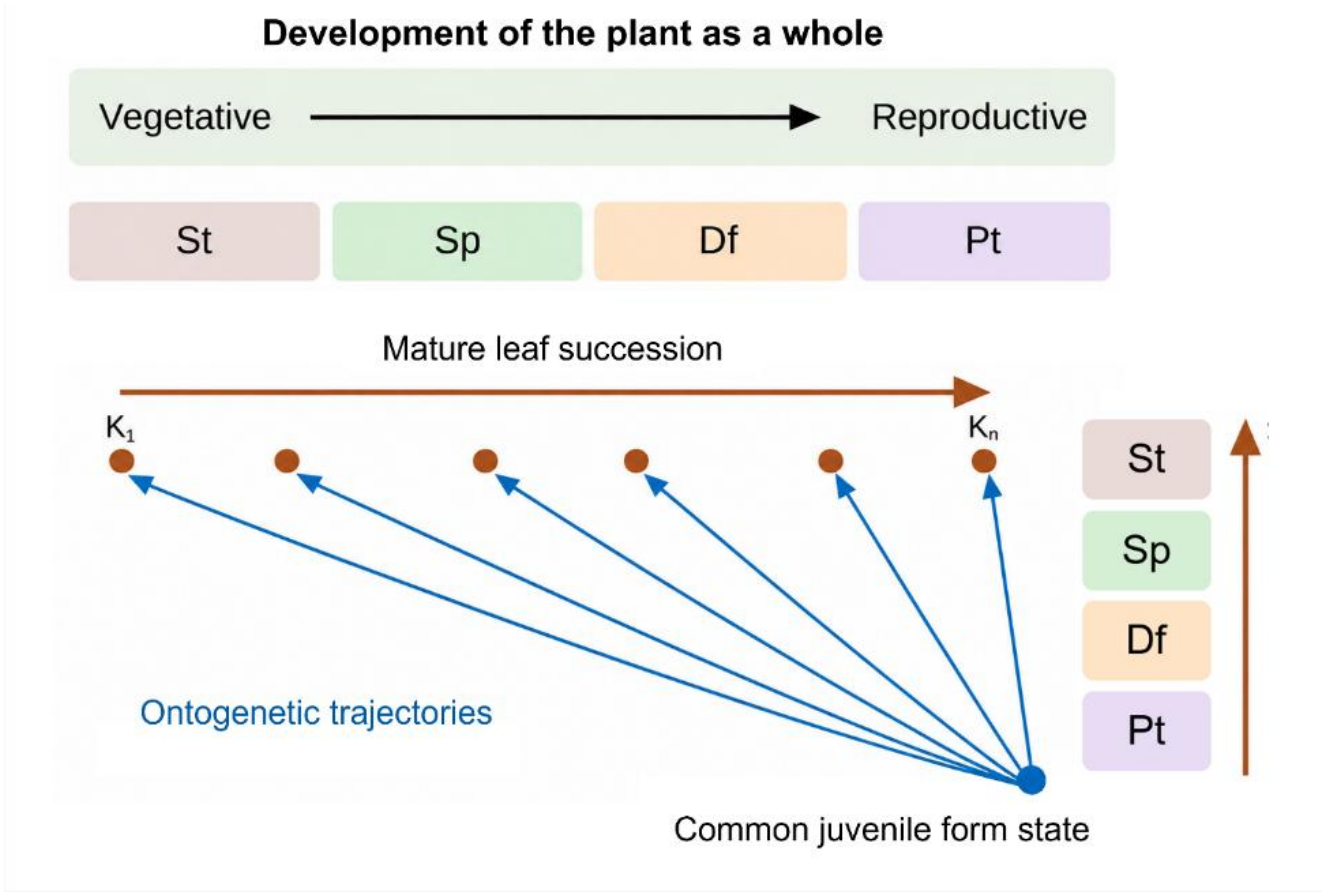
Schematic representation of the common dynamical principle of leaf metamorphosis. Brown circles represent successive mature leaf form states (K_1_–K_n_), and the blue circle represents an idealized common juvenile form state. Blue arrows represent the ontogenetic trajectories. The horizontal brown arrow indicates the direction of mature leaf succession, while the vertical brown arrow indicates the inverse ontogenetic sequence. The progressively decreasing lengths of the blue arrows schematically represent the reduction of ontogenetic form transformation along the shoot. The upper part of the diagram relates leaf metamorphosis to the development of the plant as a whole, from vegetative to reproductive development.

Let *u* ∈ [0,1] denote the normalized position of a leaf along the shoot and *φ*_*a*_(*u*) the angular position of its mature form within the common form order. A monotonically directed sequence of mature form states is expressed by

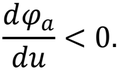

Assuming a common juvenile angular position *φ*_*j*_ smaller than all mature angular positions, the angular extent of ontogenetic form transformation is given by

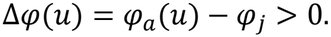

If individual leaf development proceeds monotonically through the common form order, its angular coordinate increases, whereas that of the mature leaf series decreases. The inverse directionality of the two dimensions of leaf metamorphosis thus follows from the arrangement of juvenile and mature form states.

Furthermore,

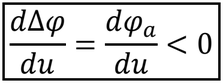

which expresses the progressive reduction of ontogenetic form transformation along the shoot. Both morphological relationships thus follow from the same elementary principle, independently of the particular geometrical shape of the developmental trajectories.

A simple analytical realization of this principle represents successive mature form states at equal angular intervals over a range of *π*. Introducing *U* ∈ [0,1] as the normalized coordinate within the complete ideal field yields

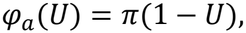

and consequently

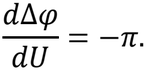

An individual leaf series may occupy only a section of this ideal field. Its normalized nodal position *u* is then related to the ideal field coordinate *U* by

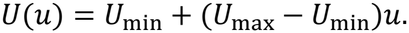

It follows that

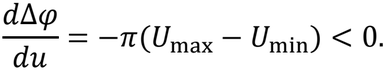

Thus, the extent of ontogenetic form transformation decreases linearly along the normalized leaf series, both in the complete ideal field and in any section thereof.

Reversing the perspective, we can express the mature form state as

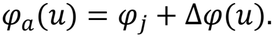

The diversity of mature leaf forms can thus be understood in terms of the progressively reduced extent to which individual leaves traverse a common form order. In this sense, mature leaf metamorphosis is a metamorphosis of leaf ontogeny.

As suggested by the observations presented in Sections 3.3 and 3.4, this metamorphosis of leaf ontogeny may reflect the changing formative activity of the plant as a whole. Stemming and spreading contribute to resource acquisition through spatial extension and areal expansion. Differentiating exhibits a structural correspondence to vegetative repetition, manifested within the individual leaf through the multiplication of directional outgrowths and within the whole plant through successive leaf formation. The increasing dominance of pointing toward the flowering region indicates the transition to reproductive development.

The complete mathematical specification of the W-curve field is provided in Supplementary Methods S2. Its empirical adequacy is examined in Section 5.

### 4.3. Geometrical Construction of the W-Curve Field

The common dynamical principle derived in the preceding section is independent of the particular geometrical shape of the developmental trajectories. Starting from Bockemühl’s integrated representation of leaf metamorphosis (Fig. 2), we now develop a specific analytical realization of this principle by introducing the radial coordinate as a measure of leaf size, thereby extending his geometrical arrangement to include both size and form transformation.

The geometrical elements of our construction belong to the class of W-curves introduced by Klein and Lie (1871). In projective geometry, W-curves are orbits of one-parameter groups of projective transformations and include straight lines, conic sections, and logarithmic spirals. We refer to their integrated configuration as a *W-curve field* (WCF)^4^. The field represents the dynamics of organic form transformation within a morphological state space.

#### Isoform rays

The radial coordinate (*r*) represents absolute leaf size, measured as the length of the curved median leaf axis, while the angular coordinate (*φ*) represents position within the hypothesized common size-independent form order. Absolute leaf size is thus distinguished from the Size component (*S*), which combines the morphometric expressions of Stemming and Spreading. All points on a given radial line represent the same constellation of the four formative tendencies in their size-independent representation. We refer to these lines as *isoform rays*. Successive mature leaf states are arranged at equal angular intervals over a range of 180°.^5^

#### Mature leaf trajectory

The mature leaf trajectory combines uniform angular progression with radial changes in leaf size. Along the shoot, leaf size may initially increase and subsequently decrease, giving rise to a characteristic movement of expansion and contraction (cf. Fig. 3). This radial movement is not necessarily coupled to the transition from Size to Form dominance. Assuming a constant relative reduction in leaf size along the normalized leaf series, the mature leaf trajectory takes the form of a logarithmic spiral. In the limiting case of constant leaf size, it reduces to a semicircle, corresponding geometrically to Bockemühl’s original arrangement. These geometrical configurations represent particular realizations of the mature leaf trajectory. More generally, the radial geometry can accommodate different patterns of leaf size variation without altering the underlying construction principle of the W-curve field.

#### Ontogenetic trajectories

Each leaf increases in size while traversing the common form order from its juvenile toward its mature form. Assuming a constant ratio of angular form change to relative size increase, the ontogenetic trajectories likewise take the form of logarithmic spirals.

#### Integrated W-curve field

The mature leaf trajectory connects the endpoints of the ontogenetic trajectories, while the isoform rays connect corresponding form states across different trajectories. The integration of these three geometrical elements yields the W-curve field (Fig. 12).

**Fig. 12.**
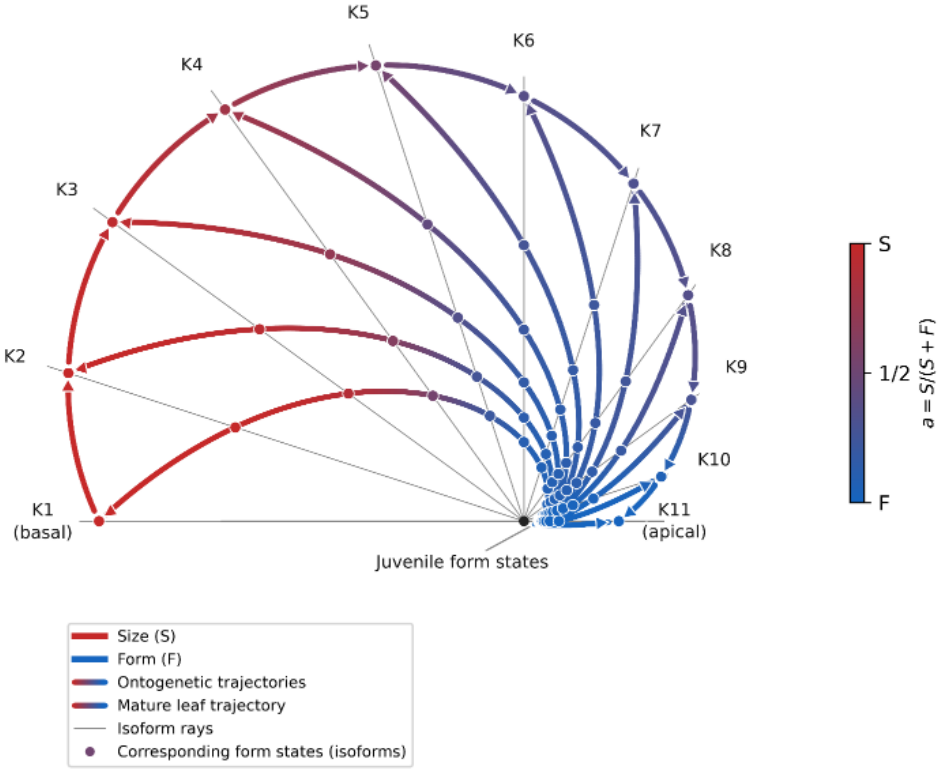
Analytical construction of the ideal W-curve field (WCF). The field comprises eleven equiangular isoform rays spanning 180°, a mature leaf trajectory connecting the mature leaf states K1– K11, and eleven logarithmic ontogenetic trajectories connecting a common juvenile form state with the respective mature form states. The mature leaf trajectory exhibits an initial expansion followed by contraction in leaf size, according to *R*(*U*) = *R*_0_exp(1.5*U* − 3*U*^2^) , where *U* ∈ [0,1] denotes position within the ideal mature leaf series. The radial coordinate represents absolute leaf size, and the angular coordinate represents position within the common size-independent form order. Circular markers indicate corresponding form states (isoforms). At all points along a given isoform ray, the four formative tendencies have identical values in their size-independent representation. Arrows indicate the opposite directions of form transformation in leaf ontogeny and mature leaf succession. Colour coding represents the relative contribution of Size (*a* = *S*/(*S* + *F*)). Different sections of this ideal field are evaluated empirically in Fig. 13.

The geometry of the analytical W-curve field differs from Bockemühl’s original schematic representation in that the radial coordinate explicitly represents leaf size. The asymmetry of the field, with the origin situated closer to the apical than to the basal mature leaf states, results from the initial increase and subsequent decrease in mature leaf size along the shoot.

## 5. Empirical Evaluation of the W-Curve Field

The empirical adequacy of the W-curve field depends on two hypotheses: that both dimensions of leaf metamorphosis follow a common size-independent form order, and that the relationship between size and form transformation can be approximated by logarithmic trajectories.

We evaluated these hypotheses using 102 developmental states of eleven leaves of *Lepidium sativum* and 52 developmental states of ten leaves of *Lapsana communis* (Section 3.2). For each species, the common form order was constructed by piecewise linear interpolation between the mean juvenile form state and the successive mature form states. Whereas mature leaf size decreases approximately exponentially in the investigated series of *L. sativum*, which does not include the lowermost cauline leaves, it initially increases and subsequently decreases in the series of *L. communis*. Both patterns were represented as different sections of the ideal W-curve field introduced in Section 4, by fitting the overall size scale and the angular extent and position of the respective field section, while retaining equal angular intervals between successive mature form states within each series. The logarithmic ontogenetic trajectories were constructed from the common juvenile reference state of each species and the respective mature leaf trajectory, without adjustment to intermediate ontogenetic states.

Two distances were calculated in the normalized four-dimensional, size-independent form space: the minimum distance to the common form order (*d*_iso_) and the distance to the form state predicted from leaf size and nodal position (*d*_WCF_). These measures evaluate the common form order and its specific analytical realization, respectively (Fig. 13; Supplementary Methods S3).

**Fig. 13.**
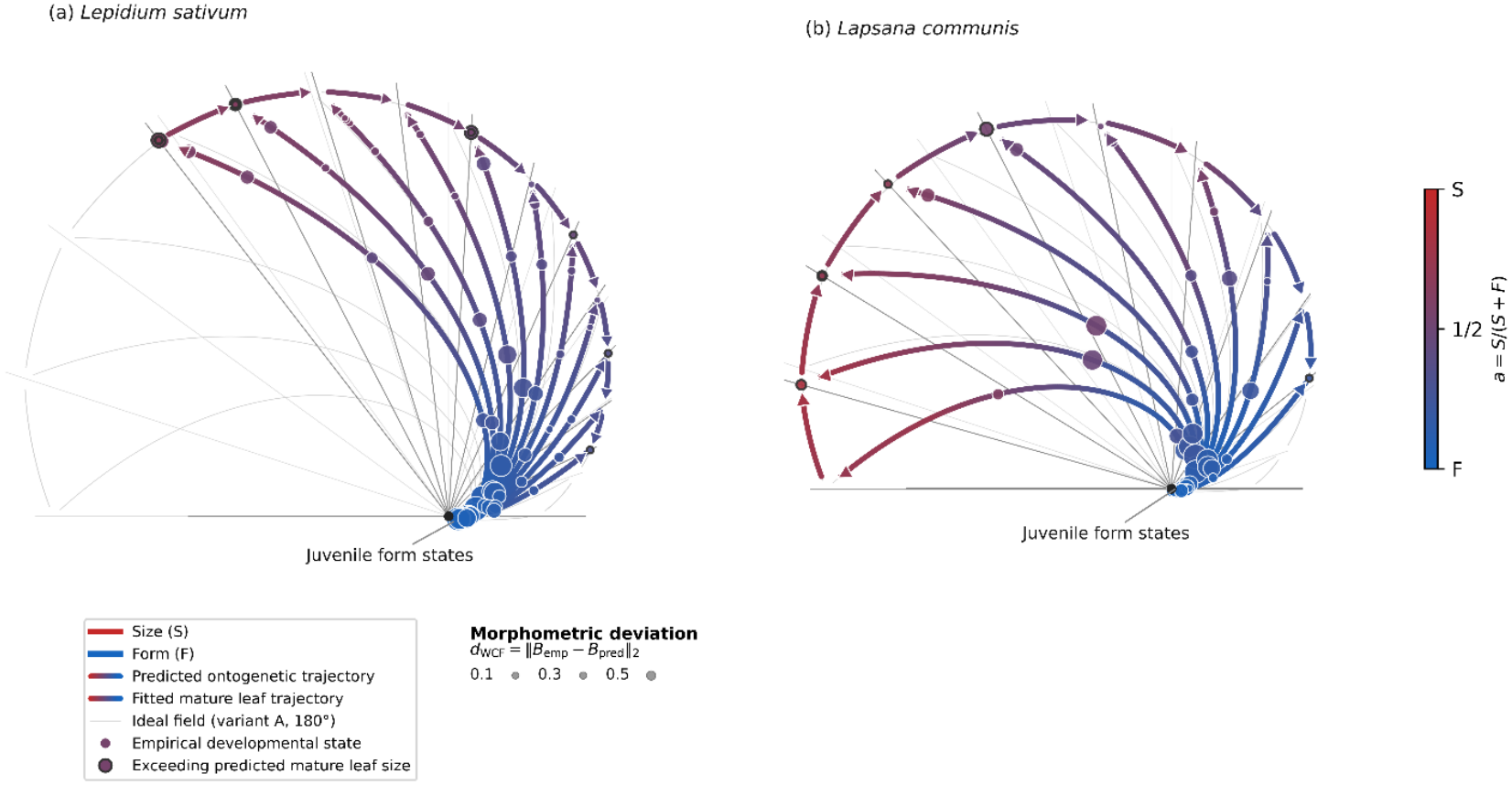
Empirical evaluation of the W-curve field (WCF) for *Lepidium sativum* (a) and *Lapsana communis* (b). Light grey lines show the complete ideal field geometry (Fig. 12), comprising equiangular isoform rays, ontogenetic trajectories in the form of logarithmic spirals, and a mature leaf trajectory exhibiting initial expansion followed by contraction in leaf size. The two empirical leaf series occupy different sections of this ideal field (*U* = 0.291– 0.860 and *U* = 0.000– 0.784, respectively). Their predicted ontogenetic trajectories and fitted mature leaf trajectories are shown in colour. Circles represent 102 developmental states of eleven leaves of *L. sativum* and 52 developmental states of ten leaves of *L. communis*. Their radial positions correspond to measured leaf sizes, except for developmental states exceeding the predicted mature leaf size, which are plotted at the predicted mature radius and marked by dark outlines. Their angular positions are determined by the analytical ontogenetic trajectories. Circle areas are proportional to the Euclidean morphometric deviation (*d*_WCF_) between empirical and predicted form states. Circle colours represent the empirical relative expression of Size and Form, while the colours of the ontogenetic and mature leaf trajectories represent the predicted expression (*a* = *S*/(*S* + *F*)). Arrows indicate the directions of form transformation.

The root mean square distances to the common form order (*d*_iso_) were 0.187 in *L. sativum* and 0.166 in *L. communis*, while the corresponding distances to the analytically predicted form states (*d*_WCF_) were 0.372 and 0.372. Thus, despite their different patterns of mature leaf size variation and their different angular extents within the ideal field, both species exhibit remarkably similar morphometric deviations from the analytically predicted form states.

Across all developmental states, the four size-independent morphometric parameters deviated from their analytically predicted values by an average of 12.0% of the normalized parameter scale in *L. sativum* and 12.7% in *L. communis*. The mean absolute deviation of the relative expression of Size and Form (*a* = *S*/(*S* + *F*)) was 3.0 and 4.9 percentage points, respectively.^6^

Despite their different patterns of leaf size variation, both species support the hypothesis of a common size-independent form order and can be represented as different sections of the same ideal W-curve field. The analytical construction captures the changing balance between Size and Form with particularly small deviations from the empirical values.

## 6. Generative Reconstruction of Leaf Metamorphosis

The preceding sections have approached leaf metamorphosis by proceeding from empirical leaf forms to the morphological principles underlying their transformations. A complementary approach is to reverse this direction of investigation and ask whether the four formative tendencies and their dynamical coordination are sufficient to construct morphologically coherent systems of leaf metamorphosis.

To explore the generative potential of these principles, we developed an interactive computational simulator in which the four tendencies are implemented as independently adjustable formative operations whose interplay produces the leaf outline as a whole. We integrated this procedure with the W-curve field to generate entire systems of interrelated developmental trajectories. The angular coordinate determines the constellation of the formative tendencies within the common form order, while the radial coordinate determines the reference scale of leaf growth (Fig. 14).

**Fig. 14.**
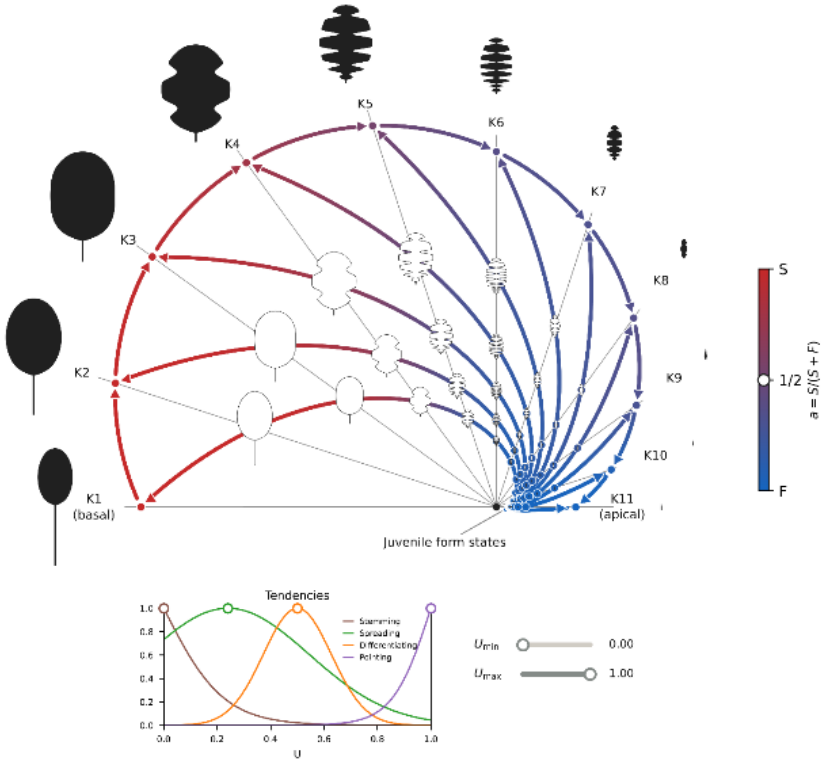
Generative reconstruction of leaf metamorphosis within the analytical W-curve field. Black silhouettes represent mature leaf forms (K1–K11), and white silhouettes represent ontogenetic form states at the intersections of the developmental trajectories with the isoform rays. Colour coding indicates the relative expression of Size and Form (a = S/(S + F)). The lower panel shows the prescribed profiles of the four formative tendencies and the controls defining the interval of the analytical form coordinate U occupied by the mature leaf series. The interactive simulator is available at https://leafsimulator.netlify.app/. The mathematical procedures underlying the generation of leaf outlines are described in the accompanying analysis code.

The profiles of the four formative tendencies can be varied independently by adjusting their amplitudes and horizontal positions. In addition, the relative weighting of Size and Form and the interval of the form order occupied by the mature leaf series can be modified interactively. A wide variety of leaf metamorphoses can thus be generated without altering the underlying geometry of the W-curve field.

To assess the morphological consistency of the generative reconstruction, we subjected the generated leaf outlines to the same morphometric analysis as the empirical leaf series. We compared the sequential order of the centroids of the four formative tendencies in mature leaf metamorphosis and individual leaf ontogeny under the default simulator settings. The morphometrically determined centroids exhibited the sequence St → Sp → Df → Pt in mature leaf metamorphosis and the reverse sequence Pt → Df → Sp → St in the mean ontogenetic centroids. The complete inverse order occurred in nine of the ten ontogenetic trajectories involving form transformation (K1–K10).

The simulator thereby distinguishes between the invariant dynamical framework of leaf metamorphosis and its variable morphological realizations. In this sense, the generative model represents a system of possible transformations governed by common formative principles.

## 7. Discussion

### 7.1. Empirical Material and Morphometric Methodology

The empirical material available for this study imposes some limitations. The analyses are based on digitized leaf drawings rather than original specimens or photographs, and absolute size calibration is unavailable for most mature leaf series. While the material encompasses a considerable diversity of mature leaf forms across species, the available ontogenetic material is restricted to three developmental series of two species (*Lepidium sativum* and *Lapsana communis*), only two of which provide absolute size information. Nevertheless, the recurrence of characteristic morphological relationships across taxonomically and morphologically diverse leaf series, their robustness to alternative analytical procedures, and the corroboration of inverse directionality by an independent morphometric approach (cf. footnote [Fourier]) provide converging evidence for the observed regularities.

Current approaches to leaf morphometry include conventional indices of length, width, and area (Tsukaya 2002; Chitwood and Sinha 2016), landmark-based geometric morphometrics (Klein and Svoboda 2017; Bryson et al. 2020; Percival et al. 2024), Fourier-based contour analysis (Chitwood and Otoni 2017a), topological analysis of the contour (Li et al. 2018), and multiscale characterization of marginal structures (Biot et al. 2016). Landmark-based approaches require homologous points on every leaf, which are difficult to identify across widely differing leaf forms (Viscosi and Cardini 2011; Chitwood and Otoni 2017a; Li et al. 2018). Our approach reduces this problem by employing four morphologically interpretable descriptors that can be applied across a broad range of leaf shapes without requiring point-by-point correspondence between their marginal structures.

### 7.2. Heteroblasty and the Order of Mature Leaf Metamorphosis

Since Goebel, changes in leaf form along the shoot have frequently been interpreted in terms of heteroblasty and associated with the transitions between juvenile, adult, and reproductive phases. Jones (1999) argued that heteroblasty and phase change have thereby been conflated, although they represent distinct aspects of plant development. More recent developmental genetic studies support this distinction: vegetative phase change and the acquisition of reproductive competence are now regarded as separate, interacting processes rather than as parts of a single program of shoot maturation, while some traits change gradually and others in a coordinated fashion along the shoot (Poethig and Fouracre 2024). Our approach presupposes neither abrupt morphological transitions nor a strict separation between vegetative and reproductive development. Instead, it describes the succession of leaf forms as a gradual, directional transformation from Size to Form dominance, extending from the basal leaves to the flower.

The recurrence of the same sequential order of the four formative tendencies across morphologically and taxonomically diverse species suggests that mature leaf metamorphosis may be understood in terms of a common underlying order of form transformation. While Chitwood and Otoni (2017b) demonstrated considerable divergence of species-specific heteroblastic trajectories in *Passiflora*, Percival et al. (2024) identified conserved patterns of heteroblastic development in grapevines and most *Passiflora* species.^7^ Our results suggest that a further level of commonality resides in the sequential order of morphologically defined formative tendencies. Species-specific leaf series can thus differ considerably in their morphological configurations and trajectories through shape space while exhibiting a common order of transformation.

The shift towards Form dominance along the mature leaf series shown in Fig. 3 corresponds to a similar shift during the reproductive season in biennial plants (Fig. 8), suggesting that this shift is linked to the transition to flowering rather than to the individual growing season. In Goethean morphology, the contraction of the leaf series towards the flower has been attributed to a “flowering impulse” that sets in at the culmination of foliage leaf formation and increasingly restrains the vegetative expansion of the leaves (Bünsow 1982). Correspondingly, developmental genetic studies in *Arabidopsis thaliana* have shown that floral induction modifies the final size and shape of leaves that are still expanding, independently of vegetative phase change (Willmann and Poethig 2011).

In section 3.4 we demonstrate environmental modulation of leaf metamorphosis. Earlier experimental studies showed that light intensity and nutritional conditions can accelerate, retard, or reverse heteroblastic changes (Njoku 1956a, 1956b; Allsopp 1967). In the investigated leaf series of *Mycelis muralis*, light and shade primarily affected the relative expression of Size and Form, whereas higher nutrient availability was associated with an increased expression of both components (see Section 7.6).

### 7.3. The Four Formative Tendencies and Their Morphometric Representation

The choice of the four morphometric descriptors is based on Bockemühl’s (1982a, 1982b) identification of four formative tendencies in leaf metamorphosis. In contrast to PCA-based morphometric approaches, which derive the principal axes of shape variation from empirical data (Langlade et al. 2005; Bensmihen et al. 2008; Chitwood et al. 2012), our morphometric coordinates are defined a priori and retain their morphological meaning across species, nodal positions, and developmental stages. Since the same descriptors quantify both the morphological differences between successive mature leaves and the morphological changes occurring during individual leaf development, they provide a common, morphologically interpretable reference system in which the sequential order and directionality of the two dimensions of leaf metamorphosis can be directly compared.

The distinction between the four formative tendencies finds partial support in classical and contemporary studies of leaf morphogenesis. Early investigations distinguished successive phases of leaf segmentation and elongation (Wretschko 1864) and examined developmental changes in petiole length, lamina proportions, and marginal differentiation (Ashby 1948; Allsopp 1967). More recent studies have shown that petiole elongation and lamina expansion exhibit different growth dynamics (Kalve et al. 2014), and that longitudinal and lateral growth can be differentially regulated (Tsukaya 2005, 2013). Marginal differentiation involves the iterative generation of directional outgrowths through spatially organized regulatory processes (Bilsborough et al. 2011). Computational and experimental studies have further demonstrated how the interplay of regional growth, marginal patterning, and localized growth inhibition can generate diverse leaf shapes (Runions et al. 2017; Kierzkowski et al. 2019).

Of particular interest are the growth patterns identified by Kierzkowski et al. (2019) in developing leaves of *A. thaliana* and *Cardamine hirsuta*. Despite their different mature forms, the leaves of both species share three successive early growth patterns: uniform anisotropic growth of the primordium during leaf initiation, followed by dynamic marginal growth patterns associated with the outgrowth of protrusions, and subsequently, in association with a tip-to-base progression of differentiation, predominantly isotropic growth of the blade and anisotropic growth along the midrib and petiole. This succession corresponds to our description of the ontogenetic sequence of formative tendencies in *Lepidium sativum*, a member of the same family: pointing, differentiating, spreading and stemming. However, the growth patterns described by Kierzkowski et al. (2019) refer to the first days of primordium development, whereas the ontogenetic series analyzed here extend to the mature leaf. The correspondence nevertheless suggests that the ontogenetic sequence of formative tendencies has a counterpart at the level of early tissue growth.

The recurrence of these relationships across morphologically diverse leaf series suggests that the four descriptors capture biologically relevant dimensions of morphological variation. This is consistent with the findings of Langlade et al. (2005) and Bensmihen et al. (2008), who showed that much of the variation in leaf size and shape can be captured by a small number of statistically derived principal components. Other aspects of leaf morphology, particularly venation patterns, are not considered in the present study. Nor does the distinction between four formative tendencies imply that they correspond to four independently regulated developmental mechanisms. Their value for the present investigation lies in making the coordination of distinguishable aspects of leaf formation quantitatively accessible.

The additional contour-based Fourier analysis (Section 3.2) provides evidence that inverse directionality can also be detected without reference to the four formative tendencies. This supports the interpretation of inverse directionality as a morphological relationship between the two dimensions of leaf metamorphosis rather than as an artefact of their representation in the four-dimensional morphometric space.

### 7.4. Mathematical and Generative Modelling of Leaf Metamorphosis

Inspired by Bockemühl’s synoptic representation (Fig. 2) and based on our empirical analysis of leaf metamorphosis, we developed an analytical W-curve field integrating the two dimensions of leaf metamorphosis within a common mathematical framework and subsequently used this framework for the generative construction of leaf forms and their developmental trajectories.

The mathematical derivation of morphological diversity has a long tradition in leaf morphology. Sporn (1926) attempted to derive diverse leaf shapes from variations of a common geometrical construction, while Smirnov and Zhelochovtsev (1932) investigated the geometrical regularities of leaf ontogeny in *Tropaeolum majus* under different environmental conditions. The latter explicitly conceived the morphogenetic field as a mathematical expression of the regularities of the organic whole rather than as an independent causal agent acting upon its components (pp. 352–354). More recent computational approaches have demonstrated how diverse leaf forms can be generated through the coordination of axial and lateral growth, marginal patterning, and regional growth regulation (Prusinkiewicz and Lindenmayer 1990; Prusinkiewicz and Runions 2012; Runions et al. 2017; Kierzkowski et al. 2019).

The analytical W-curve field developed in the present study addresses a complementary problem: the mathematical representation of the relationship between the development of individual leaves and the transformation of mature leaf forms along the shoot. A related mathematical approach was developed by Alberch et al. (1979), who represented ontogenetic development as trajectories in a space defined by size, shape, and age and investigated the transformation of these trajectories in evolution. Within the context of leaf metamorphosis, Oughou et al. (2023) recently demonstrated that the ontogenies of successive leaves of *A. thaliana* exhibit both invariant developmental patterns and systematically graded variations in growth parameters. The W-curve field provides a geometrical framework for integrating such invariant and variable aspects of organ development within a common order of form transformation and thus constitutes a specific geometrical realization of the general morphological principle derived in Section 4.2.

The empirical evaluation of the W-curve field (Section 5) demonstrates that a relatively simple geometrical construction can capture characteristic relationships between the ontogenies of successive leaves in both *Lepidium sativum* and *Lapsana communis*. Particularly noteworthy is the close agreement between the predicted and observed relative expression of Size and Form, despite larger deviations in the individual morphometric parameters. This suggests that the analytical field captures the overall direction and coordination of form transformation more closely than the particular expression of each formative tendency. The persistence of this agreement under leave-one-node-out cross-validation supports the robustness of the construction within the investigated leaf series. Further empirical studies should establish the generality of the model across a broader range of species.

The integration of generative modelling with the W-curve field (Section 6) extends previous approaches from the construction of individual leaf shapes to the construction of entire systems of interrelated developmental trajectories. This provides a means of systematically exploring the morphological consequences of variations in the expression and coordination of the formative tendencies and of formulating empirically testable hypotheses concerning both dimensions of leaf metamorphosis. The epistemological significance of this constructive approach is discussed in Section 7.8.

### 7.5 Mature Leaf Metamorphosis as a Transformation of Leaf Ontogeny

The relationship between individual leaf development and the morphological transformation of successive leaves has long attracted the attention of plant morphologists. Wretschko (1864), in his developmental studies of Umbelliferae, related the progressive simplification of leaves towards the inflorescence to the developmental stages of individual basal leaves. Ashby (1948, p. 157) explicitly raised the question of whether the regular changes in shape from node to node correspond to those occurring during the development of an individual leaf. Bockemühl’s observation of inverse directionality, quantitatively corroborated in the present study, provides a specific answer to this question: the two dimensions of leaf metamorphosis exhibit a common morphological order traversed in opposite directions. The progression from Size to Form dominance along the shoot is associated with a decreasing extent of the ontogenetic transformation from Form to Size dominance. In this precise sense, mature leaf metamorphosis is a metamorphosis of leaf ontogeny.

The relationship between ontogenetic and phylogenetic form transformation has a long history in developmental biology, from von Baer’s (1828) principle of developmental divergence and Haeckel’s (1866) biogenetic law to the theory of heterochrony reformulated by Gould (1977) and mathematically formalized by Alberch et al. (1979; for reviews, see Alberch and Blanco 1996; Abzhanov 2013; Dobreva et al. 2022). The divergence of mature leaf forms from approximately similar juvenile forms observed in this study is reminiscent of von Baer’s principle of developmental divergence. The increasing retention of juvenile morphological characteristics in successive mature leaves may furthermore be understood as an intraorganismic analogue of paedomorphosis. In contrast to paedomorphosis in the phylogenetic sense, however, this retention of juvenile form is not distributed across generations but is itself ordered as a continuous gradation along the developmental axis of a single shoot. What is distinctive about leaf metamorphosis is that the diverging ontogenies are themselves sequentially ordered within the development of a single organism. The progressive reduction of ontogenetic form transformation along the shoot thus reveals a characteristic relationship between two hierarchically nested developmental processes: the ontogeny of individual leaves and the ontogeny of the plant as a whole.

### 7.6. Leaf Metamorphosis in the Context of Whole-Plant Development

The directional shift from Size to Form in mature leaf metamorphosis appears to be closely associated with the transition from vegetative to reproductive development. This relationship, emphasized by Bockemühl (1982a) and Bünsow (1982), is supported by our quantitative comparison of leaf metamorphosis across successive growing seasons (Section 3.3). Although the three species investigated differ in the course of leaf metamorphosis during vegetative development, all exhibit a pronounced predominance of Form during the reproductive growing season. The Size–Form relationship may thus provide a morphological indicator of the developmental progression of the plant as a whole.

From a functional perspective, the predominance of Size during vegetative development is consistent with the role of foliage leaves in light interception and resource acquisition. The increasing predominance of Form towards flowering accompanies a fundamental transformation in the relationship between the plant and its environment. In animal-pollinated plants, reproductive development gives rise to organs whose morphological configuration, colour, and scent mediate interactions with the perceptual and behavioural capacities of other organisms. The transition from vegetative to reproductive development thus involves a change in the functional significance of organic form.

The observations in *Mycelis muralis* (section 3.4) suggest two distinct modes of environmental modulation of leaf metamorphosis. Whereas light and shade primarily modulate the polarity between Size and Form, nutrient availability appears to modulate the overall intensity of vegetative formation. The stronger expression of the differentiating tendency under light conditions is consistent with experimental studies of heteroblastic leaf development in other herbaceous species, in which increased irradiance resulted in more deeply lobed leaves (Njoku 1956a; Jones 1995; Clabby and Osborne 1999, p. 163). Remarkably, the morphological polarity associated with light and shade manifests itself at two organizational levels: in the relative expression of the formative tendencies within individual leaves and in the distribution of the total leaf area among successive leaves. Under light conditions, the formation of more numerous but smaller leaves corresponds to a stronger expression of differentiation at the level of the shoot, whereas under shade conditions, the formation of fewer but larger leaves corresponds to a predominance of spatial expansion.

### 7.7. Morphological Order and Molecular Regulation

The ordered transformations of leaf form described in the present study may be expected to find their expression also at the cellular and molecular levels. Rutishauser and Isler (2001) emphasized the heuristic significance of process morphology for developmental genetics, suggesting that developmental processes rather than predefined structural categories may provide particularly suitable units for investigating the relationships between gene activity and morphogenesis. The present study extends this perspective by providing a quantitative framework for investigating the molecular regulation of interrelated developmental trajectories.

Recent studies of the molecular regulation of heteroblasty have established important links between the developmental state of the plant as a whole and the morphogenesis of individual leaves. The miR156/miR172–SPL regulatory module controls vegetative phase transitions along the shoot (Wu and Poethig 2006; Wu et al. 2009), integrates metabolic signals from previously formed leaves (Yang et al. 2013; Yu et al. 2013), and influences age-dependent changes in leaf morphology and growth dynamics (Bascom 2023; Li et al. 2024a, 2024b; Soares et al. 2025). The present study suggests extending such investigations to the question of whether and how the inverse relationship between the morphodynamic trajectories of individual leaf development and mature leaf succession finds its expression in the dynamics of cellular and molecular processes. For example, genetic perturbations of the miR156–SPL regulatory system could be examined to determine whether they modify the relative expression of the four formative tendencies while preserving the inverse relationship between leaf ontogeny and mature leaf succession, or whether they also affect this relationship itself and the progressive reduction of ontogenetic form transformation along the shoot. The genetic reconstruction of essential features of *Cardamine* leaf morphology in *Arabidopsis* (Kierzkowski et al. 2019) raises the further question of whether genetic interventions can modify not only individual leaf forms but also entire systems of leaf metamorphosis.

Of particular interest in this context is the finding of Li et al. (2024a) that SPL9 expression and the expression of SPL9-activated genes increase with successive leaf positions but decline during individual leaf maturation, whereas SPL9-repressed genes exhibit the opposite pattern. This finding suggests the specific hypothesis that the expression of SPL9-activated and SPL9-repressed genes correlates with the relative predominance of Form and Size, respectively, in both dimensions of leaf metamorphosis.

An important prerequisite for these investigations is the availability of experimentally accessible species exhibiting sufficiently pronounced leaf metamorphosis. While the relatively limited variation in leaf form in *Arabidopsis thaliana* may restrict the scope of such analyses, its genetically tractable relative *Cardamine hirsuta*, as well as species of *Passiflora* exhibiting pronounced heteroblasty (cf. Soares et al. 2025), may provide more suitable model systems.

### 7.8. The Cognition of Organic Form: Towards a Constructive Process Morphology

The epistemological distinction outlined in the Introduction between investigating the causes and functions of organic forms and investigating the forms themselves has its roots in Goethe’s conception of morphology. However, Goethe regarded organic forms not as fixed configurations but as moments within a formative movement and accordingly conceived morphology as a science of transformation (*Gestaltenlehre ist Verwandlungslehre*; Goethe 1987, FA 24:349). This conception establishes the dynamics of organic form itself as a distinct object of biological inquiry (Claßen-Bockhoff 2001).

Goethe’s conception was elaborated in different directions. One influential approach was developed by Wilhelm Troll, who sought to understand morphological diversity in terms of variations of a common structural plan (cf. Claßen-Bockhoff 2001). The diversity of forms sharing such a plan arises from differences in the relative proportions of their parts (Troll 1948). Troll’s approach thus anticipates an important aspect of the present study, but its primary focus remains on morphological configurations and their proportional relationships. Bockemühl, by contrast, directed attention not merely to differences in proportions but to the transitions between them. As outlined in Section 2.1, his four formative tendencies become apparent not in individual leaf forms but in their transformations. Their cognition requires a correspondingly dynamic mode of thinking, capable of following the change of one form into another (Hueck 2026a). Whereas Troll conceived the morphological type primarily as an invariant structural pattern underlying morphological diversity (cf. Claßen-Bockhoff 2001), the type is conceived here in terms of the lawfulness of this movement.

This conception is closely related to Goethe’s understanding of the leaf as a transforming *Proteus*: “Forwards and backwards, the plant is always only leaf” (Goethe 1993, FA 15/1, p. 402). What Goethe meant by “leaf” in this context was not a particular morphological configuration but a “transcendental principal concept” (*transzendentaler Hauptbegriff*; Goethe 1987, FA 24, p. 91), an idea capable of transformation, manifesting itself in successive organic forms. The morphodynamic framework developed here gives this conception a precise formulation.^8^

Agnes Arber (1946, 1950) further developed Goethe’s morphology by emphasizing the dynamic and relational character of plant form. In her conception of *parallel becoming*, morphological diversity arises not through the transformation of mature organs into one another but through divergent developmental trajectories expressing a common formative principle (Arber 1950, 161; Claßen-Bockhoff 2001). Of particular relevance for our work is Arber’s distinction between the temporal directionality of genealogical sequences and the logical order of morphological relationships, which can be apprehended in either direction (Arber 1937, 173–175; Claßen-Bockhoff 2001). In the phenomena investigated here, this bidirectionality is manifest in organic development itself. While the development of successive foliage leaves exemplifies Arber’s *parallel becoming*, the inverse relationship between leaf ontogeny and mature leaf succession extends this concept to what might be termed *antiparallel becoming*.

The dynamic conception of morphology outlined above finds a counterpart in contemporary process philosophy of biology. Process-oriented approaches conceive of organic structures as relatively stabilized manifestations of ongoing processes (Nicholson and Dupré 2018). This view was already articulated by Bertalanffy (1952, 17) and has been developed specifically in relation to plant morphology by Sattler (1992, 1996, 2018, 2026) and Rutishauser (Sattler and Rutishauser 1997; Rutishauser and Isler 2001). Their *process morphology* seeks to overcome the dualism of structure and process by conceiving of structures themselves as combinations of developmental processes, a view that Sattler (2018) explicitly relates to Bockemühl’s formative tendencies and Arber’s concept of *parallel becoming*. Plant diversity thus constitutes a dynamic continuum of process combinations rather than a set of mutually exclusive morphological categories. Sattler (1992) further emphasized that morphological transformations involve changes in the combinations of developmental processes themselves, thus introducing a second-order dynamics of organic formation.^9^

Sattler’s approach raises the question of whether the transformations of formative processes themselves exhibit lawfulness. Minelli (2020, 2021) explored the possibility of rendering organic forms and their transformations intelligible in terms of generative rules, but emphasized the distinction between mathematically generated forms and their biological realization. Webster and Goodwin (1982, 1996; Webster 1993) developed a conception of rational morphology in which the unity of diverse organic forms resides in the law through which they can be derived as transformations of one another (cf. Cassirer 1910, 14–20). Goodwin (1982, 1989) sought to identify such generative principles in the dynamics of morphogenetic fields, which he conceived as causal mechanisms of form generation.

The epistemological significance of apprehending generative principles at the morphological level itself was explored by Brady (1987), who interpreted Goethe’s morphological law as expressing the productive unity from which individual forms can be generated. Accordingly, he characterized the transition from *Gestalt* to *Bildung* as a shift of attention from the products of formation to the “generative field of movement,” identifying Bockemühl’s four formative tendencies as a promising development of this approach. Similarly, Amrine (1987) interpreted Bockemühl’s method as the discovery of an elementary grammar of form-creating processes. In his critical discussion of Brady’s interpretation, however, Webster pointed out that successive mature leaves do not actually transform into one another and that the ideal order of their transformations must therefore be distinguished from the actual dynamics of morphogenesis (Webster and Goodwin 1996, 112–116). The present study takes up this challenge by reconstructing mature leaf metamorphosis as a lawful transformation of the actual developmental trajectories of individual leaves.

These considerations raise a more fundamental question that is central to contemporary philosophy of biology. As the limitations of mechanistic accounts of organisms are increasingly recognized, the question of the ontological foundations of organic wholeness, inherent directiveness, and agency comes to the fore (Walsh 2018; Illetterati and Gambarotto 2020; Koutroufinis 2022; Gambarotto and Nahas 2023; Meincke 2023; Hueck 2025a, 2026b). Are the ordered transformations of organic form to be understood as effects of underlying molecular and cellular causes, or do they express an intrinsic formative order of the organism itself, of which molecular and cellular processes are likewise manifestations? The latter possibility is consistent with Arber’s conception of mechanistic explanation and the cognition of inherent directiveness as complementary approaches to the same organic reality (Arber 1950, 208; cf. Straetmanns 2025; Israeli 2026). It raises the epistemological question of how this formative order can be known in its own right.

A historical analogy may be instructive. The mathematical laws of planetary motion established by Kepler and Newton are not merely descriptions of observed movements but express an order that can be reconstructed in thought and recognized through empirical observation as operative in nature. Newtonian science served as a model for Kant’s conception of natural science. Kant regarded mathematical construction as paradigmatic of genuine scientific knowledge, since it provides insight into the possibility and necessity of relationships through their construction in intuition (Kant 1998, A713/B741; 2004, AA IV:470). Yet he denied the possibility of a Newton who could render even the generation of a blade of grass intelligible through merely mechanical principles (Kant 2007, AA V:400; cf. Chen 2023). The limits of mechanical explanation, however, need not be the limits of constructive knowledge of organic nature.

Goethe’s conception of the archetypal plant (*Urpflanze*) suggests an alternative route to the constructive understanding of organic form. Goethe envisaged a morphological model and a key to its transformations that would make it possible to invent plants that, although not actually existing, could exist and would possess “an inner truth and necessity” (Goethe 1993, 401–402; cf. the epigraph of this article). Förster (2012, 274–275) interpreted this conception in terms of a constructive element and a constructive rule, drawing an epistemological parallel to Kantian construction in inner intuition. Steiner (1982, 113) likewise compared Goethe’s conception of the archetypal plant to the inner construction of mechanical concepts that can also be rediscovered in sensory experience. For Steiner, the productive principle apprehended in thinking was at the same time the formative principle operative in the organism itself (Steiner 1987, 85). He thus regarded Goethe’s morphology as establishing the foundations of a science of organic nature whose rational intelligibility would be comparable to that of mechanics, calling Goethe “the Kepler of the organic world” (Steiner 1987, 107; for detailed discussions, see Hueck 2025a, 2025b).

The generative reconstruction developed in Section 6 can be understood as a specific realization of Goethe’s conception at the level of leaf metamorphosis. Here, the *model* consists of the interplay of the four formative tendencies, while the *key* lies in the common dynamical principle governing their transformations (Section 4.2). Their integration within the analytical W-curve field makes it possible to generate not only individual leaf forms but entire systems of morphologically interrelated developmental trajectories.

Within this epistemological framework, three complementary modes of morphological inquiry can be distinguished:

- empirical morphology, concerned with the description of actual forms and their transformations;
- analytical morphology, concerned with the identification and derivation of the laws governing these transformations; and
- generative morphology, concerned with the construction of possible forms and their lawful transformations.

Whereas empirical morphology establishes morphological relationships on the basis of empirical evidence, analytical morphology renders their interdependence intelligible, and generative morphology explores the possibilities inherent in their underlying principles. Their integration thus extends morphological inquiry from actuality through lawfulness to possibility.

The mathematical necessity of the derived relationships must be distinguished from the empirical validity of their underlying morphological assumptions and the biological realizability of the generated forms. Constructive understanding and empirical testing thus constitute complementary aspects of morphological inquiry.

This approach also provides a new perspective on Goethe’s dynamic conception of the morphological type. Sattler (1996, 2018) distinguishes between classificatory types, which define mutually exclusive categories, and extreme types, which are connected by a continuum of intermediate forms. The dynamic type proposed here differs from both: it resides neither in a set of common structural properties nor in a particular region of a morphological continuum, but in the lawful movement through which diverse forms become intelligible as transformations of one another. In the case of leaf metamorphosis, this lawfulness encompasses not only the transformation of forms but also the transformation of their formative movements. The reconstruction of this dynamic type points towards a *constructive process morphology* that seeks to render organic formation intelligible in terms of its own intrinsic lawfulness through the integration of empirical investigation, mathematical derivation, and generative reconstruction.

## 8. Conclusion

The present study builds on Bockemühl’s conception of leaf metamorphosis, particularly his identification of four formative tendencies and his synoptic representation of leaf ontogeny and mature leaf metamorphosis in a common morphogenetic field. It develops these qualitative morphological insights into a quantitative, mathematical, and generative approach.

The morphometric analyses reveal a common directional order of mature leaf metamorphosis, the inverse directionality of leaf ontogeny and mature leaf metamorphosis, and the progressive reduction of ontogenetic form transformation along the shoot. The analytical W-curve field integrates these relationships into a coherent mathematical framework, whose empirical adequacy was evaluated and whose generative potential was explored computationally.

The central theoretical result is that mature leaf metamorphosis can be understood as a metamorphosis of leaf ontogeny itself. The underlying morphological order thus resides not merely in the succession of forms but in the systematic transformation of their formative processes. This order provides a new basis for experimental investigations of the molecular regulation and environmental modulation of leaf development.

By advancing Bockemühl’s qualitative morphology towards a *constructive process morphology*, the present study contributes to the development of Goethe’s conception of the dynamic morphological type into an empirically testable research programme. The unity underlying the morphological diversity of leaf forms thus becomes constructively intelligible not as an invariant form but as a common order of formative processes and their transformations.

## 9. Materials and Methods

### 9.1. Morphological Data

The analysis of mature leaf metamorphosis was based on leaf series from fourteen species representing six angiosperm families (Fig. 3). The species were selected to encompass a broad range of morphological transformations along the shoot in different plant families. The illustrations of the leaf shapes were scanned from books and arranged side by side, without altering the size of the individual leaves within each row. Most series are from Bockemühl 2003: *A. petiolata* (p. 283); *C. bursa-pastoris* (p. 331); *L. sativum* (p. 294); *R. acris* (p. 356); *R. sylvestris* (p. 305); *S. arvensis* (p. 329); *S. officinale* (p. 268) *T. maximum* (p. 203); *P. anisum* (p. 200). The series of *L. communis* in Fig. 3. is from Bockemühl 1996 (p. 40), and *T. pratense* from Bockemühl 1982b. *S. oleraceus* is from Bockemühl 1982c. *P. rhoeas* and *S. vulgaris* are a courtesy of Jan Albert Rispens (personal communication, 2026).

The analysis of individual leaf development was based on three ontogenetic datasets documented by Bockemühl (1982a, 1982b, 1996), comprising 199 developmental states of 31 leaves of *Lepidium sativum* and *Lapsana communis*. Two of these datasets, comprising 102 developmental states at eleven nodes of *L. sativum* (Bockemühl 1982a, p. 37) and 52 developmental states at ten nodes of *L. communis* (Bockemühl 1982b, p. 30-32), provided size calibration and were used for the analysis of the sequential order of the formative tendencies and the empirical evaluation of the W-curve field. The third dataset, comprising 45 developmental states at ten nodes of *L. communis* (Bockemühl 1996, p. 42), lacked size calibration. All three datasets were included in the independent, size-invariant Fourier analysis of leaf contours.

The datasets used to investigate leaf metamorphosis in relation to flowering (Fig. 8) are from Bockemühl 2003: *R. lanuginosus* (p. 362); *C. pratensis* (p. 286); and *R. sativus* (p. 327). *M. muralis* leaf series under different combinations of light and nutrient availability (Fig. 9) are from Bockemühl 1996, p. 92.

### 9.2. Digital Contour Analysis

A custom interactive contour editor was developed for the extraction and morphometric analysis of leaf outlines. Individual leaf images were separated from the original illustrations, and their contours were digitized.

For ontogenetic series providing information on the magnification of individual leaf drawings, relative leaf sizes were reconstructed before morphometric analysis. Linear dimensions and projected areas were corrected according to the respective magnification factors. This size calibration was retained for all size-dependent analyses and for the radial representation of developmental states within the W-curve field.

For each leaf, the median axis extending from the petiole base to the leaf apex was determined, taking its curvature into account where required by leaf geometry. The transition between petiole and lamina was identified along this axis.

Automatically determined contours, median axes, petiole–lamina boundaries, and morphological features could be inspected and manually corrected within the editor. In particular, identification of the petiole–lamina boundary involves morphological judgement, as also recognized by Biot et al. (2016). The resulting morphometric measurements were exported for quantitative analysis.

### 9.3. Morphometric Operationalization of the Four Formative Tendencies

The four formative tendencies distinguished by Bockemühl were operationalized by geometrical measurements of the digitized leaf outlines. These descriptors quantify morphological manifestations of the formative tendencies rather than directly measuring the underlying developmental activities.

#### Stemming (St)

Stemming was quantified as the arc length *l* of the median axis between the petiole base and the beginning of the lamina:

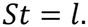

#### Spreading (Sp)

Spreading was quantified as the square root of the net projected leaf area *A*, including the petiole and excluding interior holes:

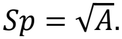

The square-root transformation expresses spreading in units of length, making its dimensional scaling consistent with that of stemming.

#### Differentiating (Df)

Differentiating was quantified by multiscale analysis of leaf contour curvature following geometric standardization of the digitized outline. Whereas spreading characterizes the areal extension of the leaf, differentiating characterizes marginal articulation at comparable relative length and breadth.

Let *C* denote the straight-line distance between the endpoints of the median axis and *A* the net projected leaf area. The coordinate component perpendicular to the axis chord was multiplied by the transverse scaling factor

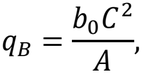

where *b*_0_ = 0.15. This transformation standardizes the ratio of projected leaf area to squared chord length:

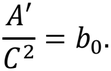

All coordinates were subsequently scaled uniformly so that the arc length of the transformed median axis equalled 500 px. Both transformations were applied to the median axis, the outer contour, and any interior contours.

Marginal articulation was quantified from the inward turning of the standardized outer contour across multiple smoothing scales. The resulting curvature measures were integrated over the logarithmic scale coordinate to obtain a dimensionless descriptor of contour differentiation.

Geometric standardization was applied exclusively for the calculation of differentiating. Stemming, spreading, and pointing were determined from the original leaf geometry. The computational procedure and the empirical justification of the reference parameters are provided in Supplementary Methods S1.1.

#### Pointing (Pt)

Pointing was quantified by the acuteness of the leaf apex. The local apical angle *α* was transformed into a dimensionless measure:

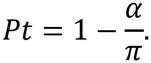

Higher values correspond to more acute apical configurations. The numerical procedure for identifying the apex and determining its local angle is documented in Supplementary Methods S1.1 and in the accompanying source code.

### 9.4. Normalization and Size–Form Polarization

Two distinct morphometric representations were employed, depending on whether changes in overall leaf size were to be retained or excluded from the analysis.

#### Size-dependent representation

To characterize the changing expression of the four formative tendencies along mature and ontogenetic leaf series, stemming and spreading were retained as linear size measures, while differentiating and pointing were represented by their respective dimensionless indices.

Each morphometric parameter was normalized to its maximum within the relevant reference dataset:

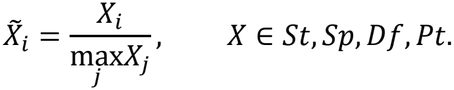

For mature leaf series, normalization was performed separately for each species. For the comparison of individual ontogenetic profiles, normalization was performed separately for each leaf trajectory. For comparisons between ontogenetic trajectories within the same plant, common normalization factors were determined from all nodes and developmental stages.

For comparisons between successive growing seasons or environmental conditions, common normalization factors were used across the respective leaf series. For the four leaf series of *Mycelis muralis*, relative leaf sizes were reconstructed from Bockemühl’s original illustration before common normalization. The geometric calibration procedure and the resulting scaling factors are documented in Supplementary Methods S1.6.

The two complementary components Size and Form were calculated as

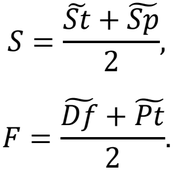

Neither component was independently renormalized after its calculation. Their relative expression was characterized by

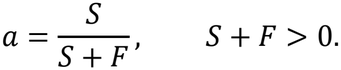

Values of *a* > 0.5 indicate Size dominance, whereas values of *a* < 0.5 indicate Form dominance.

#### Size-independent representation

To distinguish form transformation from changes in overall leaf size, stemming and spreading were divided by the total arc length *L* of the leaf median axis, yielding the morphometric vector

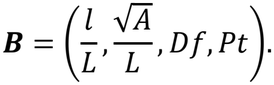

This representation removes the explicit dependence of stemming and spreading on absolute leaf size. Differentiating and pointing characterize geometrical properties of the leaf outline independently of its absolute dimensions in their mathematical definition, although numerical estimates may exhibit some dependence on contour resolution and sampling.

The four components were subsequently normalized for the calculation of morphometric distances in the empirical evaluation of the W-curve field (Supplementary Methods S3).

### 9.5. Directionality of Form Transformation

The sequential order of the four formative tendencies was characterized by the centroids of their expression profiles. For a normalized sequence coordinate *τ* ∈ [0,1] and a formative tendency represented by the function *X*(*τ*), its centroid is defined as

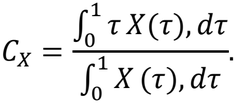

For discrete developmental sequences, the centroid was calculated as

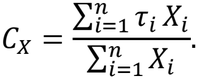

where *X*_*i*_ denotes the expression of the formative tendency at the normalized sequence position *τ*_*i*_.

The centroid characterizes the overall position of a formative tendency within a sequence, taking its complete expression profile into account rather than relying exclusively on the position of its maximum.

Centroids were calculated directly from the measured expression profiles, independently of the smoothed profiles used for graphical representation. The computational procedures are specified in Supplementary Methods S1.2.

For mature leaf series, the sequence coordinate was defined by normalized nodal position, and centroids were calculated by exact integration of the piecewise linear profiles. For individual leaf development, successive developmental stages were assigned equal intervals within the normalized developmental sequence, and centroids were calculated as intensity-weighted means of the stage positions. In both cases, the morphometric values were normalized to their respective maxima without subtraction of the minimum. For *Lepidium sativum*, an additional analysis using normalized chronological developmental time was performed (Supplementary Methods and Results S1.4).

Mean centroids of mature leaf series were calculated with equal weighting of species. For ontogenetic leaf series, individual leaf trajectories were weighted equally within each species.

The robustness of the sequential order of the four formative tendencies in mature leaf metamorphosis was assessed by bootstrap resampling of species with replacement (20,000 resamples). In each bootstrap sample, the mean centroids and their sequential order were determined.

For the two size-calibrated ontogenetic datasets, bootstrap resampling was performed separately for each species, using individual leaf trajectories as resampling units. The frequency with which the complete inverse order of the mean centroids (Pt → Df → Sp → St) was retained was determined. Bootstrap confidence intervals were calculated for the mean centroids.

Since the ontogenetic trajectories of each species originated from a single plant, these bootstrap analyses characterize the robustness of the observed sequential order within the investigated developmental series rather than its statistical generality across independently sampled plants.

For the comparison of environmental conditions, the overall expression of Size and Form was additionally quantified by integrating their respective profiles over normalized nodal position:

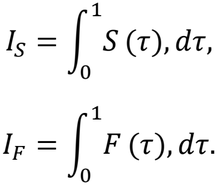

### 9.6. Independent Fourier-Based Analysis of Leaf Contours

To assess whether the observed inverse directionality of leaf ontogeny and mature leaf metamorphosis depends on the choice of the four morphometric descriptors, an independent contour-based Fourier analysis was performed. This analysis included all three ontogenetic datasets, comprising 199 developmental states at 31 nodes of *Lepidium sativum* and *Lapsana communis*.

Leaf contours were represented by Fourier descriptors invariant to uniform scaling, translation, and rotation. For each ontogenetic state, the morphologically closest mature leaf of the respective plant was identified, excluding the mature form of the leaf whose developmental trajectory was being analyzed.

For each individual leaf trajectory, the association between developmental stage and the nodal position of the morphologically closest mature leaf was quantified using Spearman’s rank correlation coefficient. Negative correlations indicate an overall inverse relationship between the direction of ontogenetic form transformation and that of mature leaf succession.

To assess the robustness of the results to the resolution of contour representation, the analysis was repeated using 10, 20, and 40 Fourier harmonics. Computational details and supplementary results are provided in Supplementary Methods and Results S1.5.

### 9.7. Empirical Evaluation of the W-Curve Field

The empirical evaluation was based on the analytical construction of the W-curve field described in Section 4 and mathematically specified in Supplementary Methods S2.

For each species, the common form order was constructed by piecewise linear interpolation between the mean juvenile form state and the successive mature form states in normalized four-dimensional, size-independent morphometric space.

The empirical mature leaf series were represented as sections of the ideal field by estimating their overall size scale, angular position, and angular extent. The functional form of the mature leaf trajectory and its shape parameters were retained across species. The corresponding logarithmic ontogenetic trajectories were constructed without adjustment to intermediate developmental states.

Agreement between empirical and predicted form states was quantified using the two distance measures defined in Section 5 (*d*_iso_ and *d*_WCF_). Overall agreement was characterized by root mean square distances and mean absolute deviations of the normalized morphometric components. Agreement in the relative expression of Size and Form was evaluated separately.

Model robustness was assessed by leave-one-node-out cross-validation, recalculating all empirically determined model parameters from the remaining leaf trajectories while retaining their original normalized nodal positions. Prediction errors were evaluated both across all developmental states and separately for intermediate developmental states.

The parameter estimation procedures, mathematical definitions of the distance measures, and detailed numerical results are provided in Supplementary Methods and Results S3.

### 9.8. Generative Reconstruction of Leaf Form

The generative reconstruction comprises two computational steps: the determination of the constellation of the four formative tendencies at a given position within the common form order, and the construction of a leaf outline from this constellation at the geometric reference scale determined by the radial coordinate of the W-curve field.

Stemming, spreading, differentiating, and pointing were implemented as independently adjustable formative operations governing petiole elongation, lamina expansion, marginal articulation, and tip formation, respectively. Their coordinated variation within the W-curve field enables the generation of mature leaf series and the corresponding ontogenetic trajectories.

For morphometric evaluation under the default simulator settings (version 7.3), 101 equally spaced states of the mature leaf series and 101 states along each of the eleven ontogenetic trajectories were generated. Mature leaf outlines were generated at a common geometric reference scale. Ontogenetic states were sampled at equal intervals of the normalized logarithmic size coordinate.

The generated contours were analyzed using the same morphometric descriptors and centroid calculation procedures as the empirical leaf series. Size-dependent and size-independent morphometric representations were distinguished as described in Section 9.4. For the ontogenetic analysis, the radial coordinate was incorporated into the size-dependent representation of stemming and spreading, while differentiating and pointing were evaluated at a common geometric reference scale.

The mathematical specification of the generative model, the computational implementation, and the detailed procedures and results of its morphometric evaluation are provided in Supplementary Methods and Results S4.

## Footnotes

1 We use the term *leaf metamorphosis* in preference to *heteroblasty* because it encompasses both the transformation of successive mature leaf forms and the ontogenetic transformation of individual leaves. The term *heteroblasty*, originally introduced by Goebel (1900, 1908) to designate pronounced changes in leaf morphology along the shoot in contrast to the gradual changes associated with *homoblasty* (Zotz et al. 2011), is also used in a broader sense in recent literature, encompassing gradual changes in leaf form (Maugarny-Calès and Laufs 2018; Nakayama 2024).

2 To assess whether the observed inverse directionality of leaf ontogeny and mature leaf metamorphosis depends on the choice of our four morphometric descriptors, we performed an additional contour-based Fourier analysis of three ontogenetic series comprising 199 developmental states at 31 nodes of *Lepidium sativum* and *Lapsana communis*. Using size-, position-, and rotation-independent Fourier descriptors, each ontogenetic state was assigned to its morphologically closest mature leaf, excluding the mature form of the respective leaf itself. Spearman rank correlations between developmental stage and the nodal position of the closest mature form were negative in 23 cases (74.2%) and positive in eight. Negative correlations predominated in all three series (9 of 11, 7 of 10, and 7 of 10 nodes, respectively). Positive correlations were confined to the upper leaves, in which juvenile and mature forms are morphologically less distinct owing to the reduced extent of ontogenetic form transformation. These results were consistent across 10, 20, and 40 Fourier harmonics, providing independent morphometric support for the predominantly inverse directionality of the two dimensions of leaf metamorphosis.

3 The effects of irradiance and nitrate availability on growth and biomass allocation in *Mycelis muralis* have also been investigated by Clabby and Osborne (1997), who found that low irradiance and high nitrate availability favored relative biomass allocation to leaves rather than roots. The same authors documented more deeply dissected leaf margins, pointed tips, and smaller terminal lobes in plants growing under high-light conditions (Clabby and Osborne 1999, Fig. 3).

4 For geometrical treatments of W-curves (also referred to as *path curves*), see Edwards (2003) and Ostheimer and Ziegler (1996); for their application to organic morphology, see Edwards (1993).

5 To assess the effect of the equidistant angular spacing, we also constructed the WCF with angular intervals proportional to the measured morphological distances between successive mature leaves of *Lepidium sativum* (cf. Section 5.). This species-specific parameterization yielded only a marginal improvement in morphometric prediction. For simplicity, we therefore retain equidistant angular spacing throughout.

6 Leave-one-node-out cross-validation, in which all empirically determined model parameters were recalculated excluding the developmental series of the respective node, yielded root mean square distances (*d*_iso_) of 0.201 and 0.198 and corresponding distances (*d*_WCF_) of 0.381 and 0.397 for *L. sativum* and *L. communis*, respectively. The mean absolute morphometric deviations were 12.8% and 14.3%, and the mean absolute deviations in the relative expression of Size and Form were 3.3 and 6.1 percentage points, respectively. When only intermediate developmental states were evaluated, the corresponding root mean square distances (*d*_iso_) were 0.223 and 0.204, and (*d*_WCF_) were 0.426 and 0.460. The relatively small increase in prediction errors under cross-validation indicates that the agreement is not strongly dependent on the inclusion of individual leaf series in model calibration (see Supplementary Methods and Results S3).

7 Since Goebel, heteroblasty has been associated with pronounced and relatively abrupt changes in leaf form, whereas Allsopp (1967) regarded gradual changes as characteristic of most herbaceous plants. Studies of individual morphological parameters have described approximately linear as well as markedly nonlinear, often cyclic, trajectories (Ashby 1948, pp. 156–157).

8 Our investigation refers specifically to the leaf rather than to the plant as a whole. An intriguing extension of the present approach would be to also derive the structural configurations of the flower and fruit from dynamic principles of metamorphosis. Goethe’s contemporary Voigt distinguished between metamorphosis in temporal succession (*Nacheinander*) in the foliage leaves, in spatial juxtaposition (*Nebeneinander*) in the flower, and in mutual interpenetration (*Ineinander*) in the fruit (Voigt 1817, pp. 440–441). Following this conception, one might add the division from a common structure (*Auseinander*) in the seed. This distinction suggests a further dimension of metamorphosis: the transition from predominantly one-dimensional succession along the shoot to two-dimensional arrangement in the flower and three-dimensional integration in the fruit, with the seed representing, in an ideal sense, the zero-dimensional concentration of the entire plant. The spatial organization of the plant might thus itself be understood as a metamorphosis of its formative dynamics.

9 The common dynamical principle derived in the present study is not tied to the particular choice of the four formative tendencies but concerns the relationship between the developmental trajectories of successive leaves. Whether comparable principles can be identified across the wider diversity of plant morphogenesis remains an open question.

