## Supplements for "On Process and Form - Dynamic Metamorphosis of the Plant Leaf Towards A Constructive Process Morphology"


Christoph J. Hueck[1]* and Michael Rahnfeld[2]

[1] Akanthos Academy, Zur Uhlandshöhe 10, D-70188 Stuttgart, Germany [2] Dresden International University (DIU), Freiberger Str. 37, D-01067 Dresden, Germany

* Corresponding author: Christoph J. Hueck. E-mail: hueck@akanthos-akademie.de. ORCID: https://orcid.org/0009-0008-2513-1919


### Supplementary Methods and Results

#### S1. Morphometric Methods and Supplementary Empirical Results

##### S1.1. Reference parameters for the differentiating descriptor

For 221 adult leaves of the 14 species, the ratio $A/C^2$ (net silhouette area divided by the squared chord length of the median axis) ranges from 0.045 to 0.569 (first quartile 0.100, median 0.133, third quartile 0.189). The adopted value $b_0 = 0.15$ lies close to this median. Values $b_0 \in \{0.10,0.20,0.25,0.30\}$ alter the transverse scale factor but leave the qualitative shape of species-mean differentiating profiles largely unchanged at the resolution of the present analysis.

**Reference arc length (500 px).**

Reference arc lengths of 250, 500, 1000, and 2000 px were evaluated on 420 digitized leaf states. With 500 px as the working standard, median relative differences in Df at 1000 and 2000 px remain below 0.014 (Spearman rank correlation $\rho > 0.9997$). At 250 px, relative deviations are larger in a small subset of ontogenetic leaves (maximum $\approx 16\%$). The pair $b_0 = 0.15$ and 500 px arc length was adopted as a fixed, reproducible convention for all analyses reported here.

##### S1.2. Numerical calculation of centroids

For mature leaf series, centroids were calculated from piecewise linear profiles. For successive observations $(t_i, x_i)$ and $(t_{i+1}, x_{i+1})$, with $h_i = t_{i+1} - t_i$, the exact segment integrals are

$$D_i = \frac{h_i}{2}(x_i + x_{i+1}), \qquad M_i = \frac{h_i}{6}[t_i(2x_i + x_{i+1}) + t_{i+1}(x_i + 2x_{i+1})].$$

The centroid is $C_X = \sum_i M_i / \sum_i D_i$.

For ontogenetic leaf series, centroids were calculated as discrete intensity-weighted means:

$$C_X = \frac{\sum_{i=1}^{n} \tau_i X_i}{\sum_{i=1}^{n} X_i}.$$

In both cases, normalization to the respective maximum preserves the original zero point of each morphometric descriptor. Multiplication of an entire profile by a positive constant does not affect its centroid. Species were weighted equally in the mean centroid calculation. The complete adult order St → Sp → Df → Pt occurred in 99.2% of 20,000 species-level bootstrap resamples (Fig. 4).

**Table S1.** Individual and mean centroids of the mature leaf series (Fig. 4b).

| Species | St | Sp | Df | Pt |
| --- | ---: | ---: | ---: | ---: |
| *Papaver rhoeas* | 0.439 | 0.558 | 0.655 | 0.559 |
| *Ranunculus acris* | 0.313 | 0.424 | 0.469 | 0.534 |
| *Trifolium pratense* | 0.381 | 0.480 | 0.461 | 0.640 |
| *Alliaria petiolata* | 0.349 | 0.493 | 0.565 | 0.647 |
| *Capsella bursa-pastoris* | 0.272 | 0.419 | 0.504 | 0.589 |
| *Lepidium sativum* | 0.401 | 0.437 | 0.360 | 0.576 |
| *Rorippa sylvestris* | 0.335 | 0.469 | 0.534 | 0.585 |
| *Sinapis arvensis* | 0.383 | 0.517 | 0.636 | 0.618 |
| *Sisymbrium officinale* | 0.505 | 0.568 | 0.609 | 0.583 |
| *Lapsana communis* | 0.376 | 0.506 | 0.487 | 0.634 |
| *Senecio vulgaris* | 0.340 | 0.471 | 0.607 | 0.602 |
| *Sonchus oleraceus* | 0.468 | 0.566 | 0.572 | 0.615 |
| *Tordylium maximum* | 0.383 | 0.550 | 0.619 | 0.612 |
| *Pimpinella anisum* | 0.391 | 0.444 | 0.560 | 0.565 |
| Mean | 0.381 | 0.493 | 0.545 | 0.597 |

#### S1.3. Ontogenetic leaf development in *Lapsana communis*

The size-calibrated series comprises 52 developmental states at ten nodes. Figures S1 and S2 complement the corresponding representation and analysis of *Lepidium sativum* in Figs. 2 and 6.

*Abb. 12*

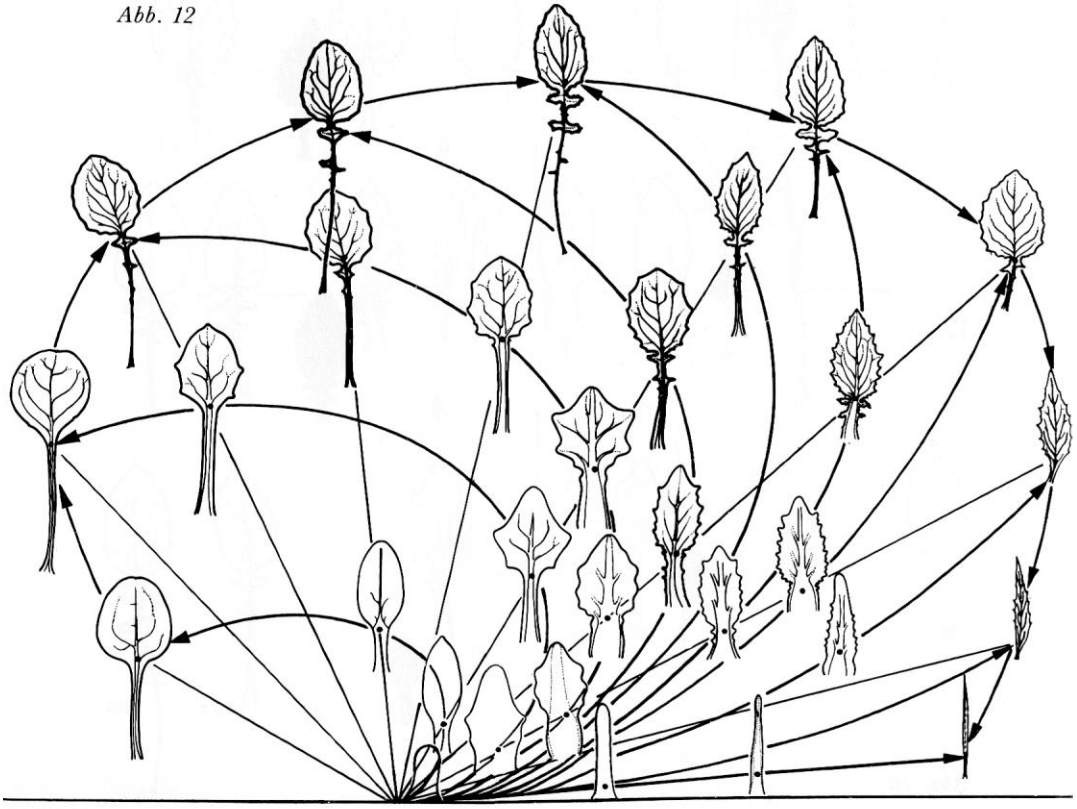

**Fig. S1.** Bockemühl’s synoptic representation of leaf metamorphosis in *Lapsana communis* (Bockemühl 1982b, Fig. 12). The arrangement illustrates the relationships between individual leaf development and the succession of mature leaf forms along the shoot.

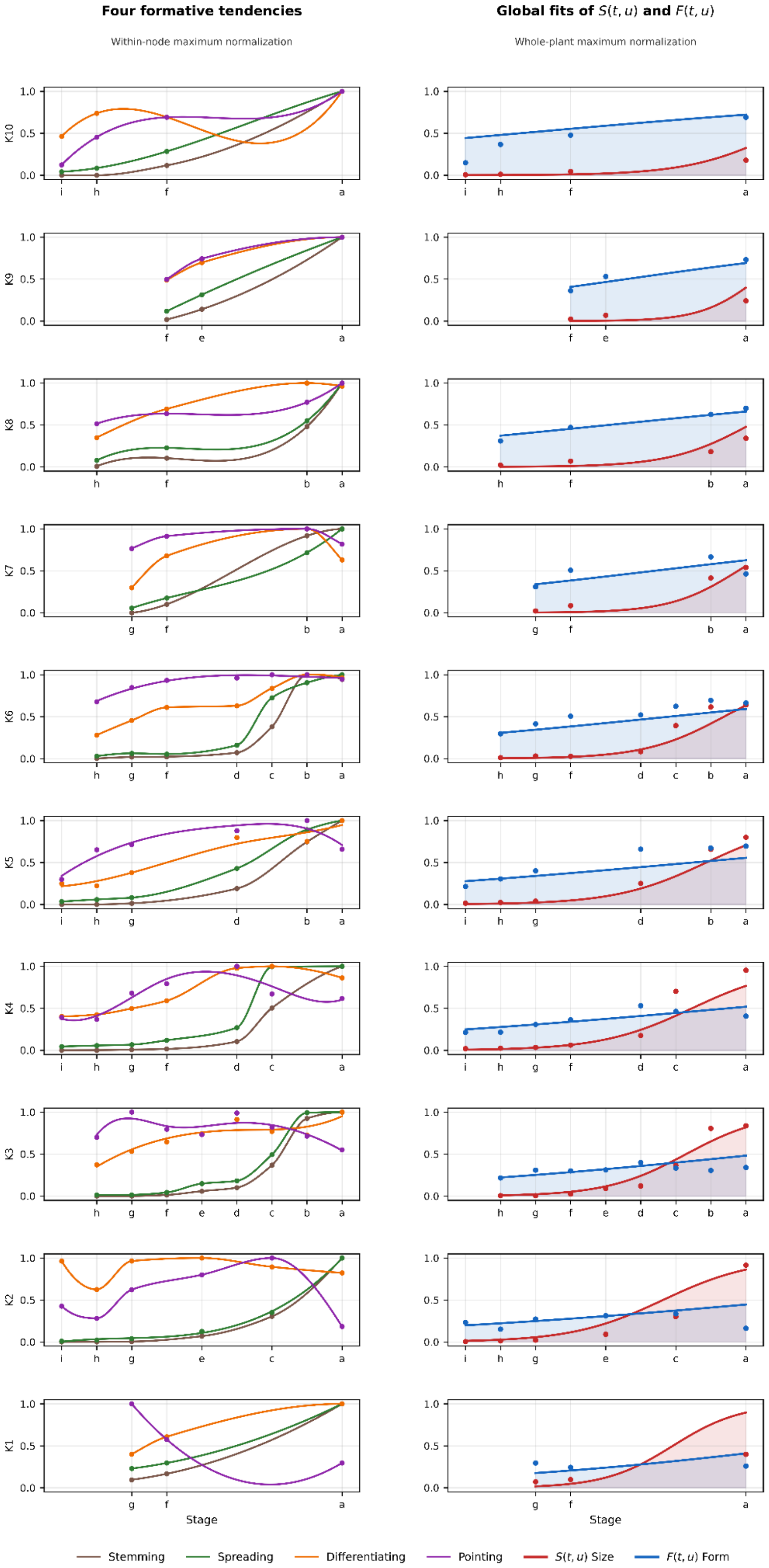

Four formative tendencies
Within-node maximum normalization
Global fits of $S(t, u)$ and $F(t, u)$
Whole-plant maximum normalization
K10
1.0
0.5
0.0
i h f a
1.0
0.5
0.0
i h f a
K9
1.0
0.5
0.0
f e a
1.0
0.5
0.0
f e a
K8
1.0
0.5
0.0
h f b a
1.0
0.5
0.0
h f b a
K7
1.0
0.5
0.0
g f b a
1.0
0.5
0.0
g f b a
K6
1.0
0.5
0.0
h g f d c b a
1.0
0.5
0.0
h g f d c b a
K5
1.0
0.5
0.0
i h g d b a
1.0
0.5
0.0
i h g d b a
K4
1.0
0.5
0.0
i h g f d c a
1.0
0.5
0.0
i h g f d c a
K3
1.0
0.5
0.0
h g f e d c b a
1.0
0.5
0.0
h g f e d c b a
K2
1.0
0.5
0.0
i h g e c a
1.0
0.5
0.0
i h g e c a
K1
1.0
0.5
0.0
g f a
Stage
1.0
0.5
0.0
g f a
Stage
Stemming
Spreading
Differentiating
Pointing
$S(t, u)$ Size
$F(t, u)$ Form

**Fig. S2.** Ontogenetic leaf development at ten successive nodes of *Lapsana communis*. Left panels: profiles of the four formative tendencies, normalized to their respective maxima within each ontogenetic series. Right panels: Size (red) and Form (blue), based on common normalization across all nodes and developmental stages. Points represent individual measurements; continuous curves represent fitted profiles. Developmental series from Bockemühl (1982b).

The corresponding centroid analysis is presented in Fig. 7c of the main text.

#### S1.4. Ontogenetic centroids: developmental stage versus chronological time

For the stage-based analysis, the observed developmental states of each leaf were assigned equally spaced positions, $\tau_i = (i - 1)/(n - 1)$. For the chronological comparison in *L. sativum*, the observed ages were normalized separately within each trajectory, $\tau_i = (t_i - t_{\min})/(t_{\max} - t_{\min})$. The 13 documented stage ages were 1, 2, 3, 7, 9, 12, 15, 19, 21, 25, 30, 37 and 49 days. Both analyses used the discrete intensity-weighted centroid in S1.2; only the sequence coordinate was changed. No additional weighting by elapsed time was applied. Individual leaf trajectories were weighted equally within each species.

**Table S2.** Individual and mean ontogenetic centroids: *L. sativum*, equally spaced observed stages.

| Node | St | Sp | Df | Pt |
|---|---:|---:|---:|---:|
| K1 | 0.770 | 0.720 | 0.604 | 0.486 |
| K2 | 0.769 | 0.722 | 0.578 | 0.510 |
| K3 | 0.766 | 0.734 | 0.567 | 0.480 |
| K4 | 0.789 | 0.767 | 0.603 | 0.514 |
| K5 | 0.806 | 0.752 | 0.586 | 0.505 |
| K6 | 0.840 | 0.780 | 0.602 | 0.538 |
| K7 | 0.834 | 0.791 | 0.578 | 0.542 |
| K8 | 0.853 | 0.798 | 0.575 | 0.556 |
| K9 | 0.863 | 0.775 | 0.576 | 0.567 |
| K10 | 0.890 | 0.793 | 0.558 | 0.558 |
| K11 | 0.865 | 0.765 | 0.521 | 0.560 |
| Mean | 0.822 | 0.763 | 0.577 | 0.529 |

**Table S3.** Individual and mean ontogenetic centroids: *L. communis*, equally spaced observed stages.

| Node | St | Sp | Df | Pt |
|---|---:|---:|---:|---:|
| K1 | 0.858 | 0.753 | 0.649 | 0.312 |
| K2 | 0.934 | 0.889 | 0.503 | 0.533 |
| K3 | 0.868 | 0.826 | 0.574 | 0.476 |
| K4 | 0.919 | 0.823 | 0.605 | 0.559 |
| K5 | 0.880 | 0.808 | 0.669 | 0.571 |
| K6 | 0.852 | 0.799 | 0.618 | 0.531 |
| K7 | 0.815 | 0.789 | 0.584 | 0.512 |

| Node | St | Sp | Df | Pt |
|---|---:|---:|---:|---:|
| K8 | 0.851 | 0.778 | 0.619 | 0.591 |
| K9 | 0.923 | 0.808 | 0.617 | 0.612 |
| K10 | 0.964 | 0.863 | 0.590 | 0.711 |
| Mean | 0.887 | 0.814 | 0.603 | 0.541 |

**Table S4.** Individual and mean ontogenetic centroids: *L. sativum*, normalized chronological ages.

| Node | St | Sp | Df | Pt |
|---|---:|---:|---:|---:|
| K1 | 0.586 | 0.539 | 0.432 | 0.318 |
| K2 | 0.587 | 0.543 | 0.407 | 0.349 |
| K3 | 0.577 | 0.549 | 0.402 | 0.335 |
| K4 | 0.628 | 0.612 | 0.460 | 0.386 |
| K5 | 0.646 | 0.578 | 0.404 | 0.334 |
| K6 | 0.686 | 0.619 | 0.422 | 0.376 |
| K7 | 0.711 | 0.670 | 0.415 | 0.387 |
| K8 | 0.729 | 0.668 | 0.382 | 0.363 |
| K9 | 0.780 | 0.674 | 0.411 | 0.403 |
| K10 | 0.825 | 0.712 | 0.394 | 0.392 |
| K11 | 0.787 | 0.677 | 0.358 | 0.401 |
| Mean | 0.686 | 0.622 | 0.408 | 0.368 |

The mean inverse order Pt → Df → Sp → St is retained with both developmental coordinates. The complete inverse order occurs at 10 of 11 nodes in *L. sativum* with either coordinate and at 8 of 10 nodes in *L. communis* with the stage-based coordinate.

**Table S5.** Mean centroids and 95% percentile bootstrap confidence intervals for Figs. 4b and 7.

| Series | Tendency | Mean | 95% CI |
|---|---|---:|---|
| Adult | St | 0.381 | 0.350–0.412 |
| Adult | Sp | 0.493 | 0.467–0.520 |
| Adult | Df | 0.545 | 0.503–0.585 |
| Adult | Pt | 0.597 | 0.580–0.613 |
| Lepidium | St | 0.822 | 0.798–0.847 |
| Lepidium | Sp | 0.763 | 0.747–0.779 |
| Lepidium | Df | 0.577 | 0.563–0.589 |
| Lepidium | Pt | 0.529 | 0.511–0.546 |
| Lapsana | St | 0.887 | 0.860–0.914 |
| Lapsana | Sp | 0.814 | 0.791–0.838 |
| Lapsana | Df | 0.603 | 0.574–0.628 |
| Lapsana | Pt | 0.541 | 0.477–0.598 |

Bootstrap resampling (20,000 resamples; NumPy random generator seed 42, applied sequentially to the adult, stage-based *L. sativum*, stage-based *L. communis*, and chronological *L. sativum* datasets) retained the complete mean order in 19,844, 19,999, 19,422 and 19,982 resamples, respectively (99.22%, 99.995%, 97.11% and 99.91%).

#### S1.5. Independent Fourier-based analysis

The contour-based analysis described in Section 9.6 was repeated with 10, 20 and 40 harmonics. For each leaf trajectory, Spearman’s rank correlation relates developmental stage to the nodal position of the closest mature form, excluding the mature form of the developing leaf itself. Table S6 gives the individual correlations.

**Table S6.** Spearman correlations by node and number of Fourier harmonics.

| Series | Node | 10 | 20 | 40 |
| --- | ---: | ---: | ---: | ---: |
| *L. sativum* | K1 | -0.904 | -0.876 | -0.876 |
| *L. sativum* | K2 | -0.900 | -0.900 | -0.900 |
| *L. sativum* | K3 | -0.623 | -0.645 | -0.645 |
| *L. sativum* | K4 | -0.583 | -0.583 | -0.583 |
| *L. sativum* | K5 | -0.290 | -0.290 | -0.290 |
| *L. sativum* | K6 | -0.578 | -0.578 | -0.578 |
| *L. sativum* | K7 | 0.109 | 0.109 | 0.109 |
| *L. sativum* | K8 | -0.140 | -0.140 | -0.140 |
| *L. sativum* | K9 | 0.556 | 0.556 | 0.556 |
| *L. sativum* | K10 | -0.430 | -0.430 | -0.430 |
| *L. sativum* | K11 | -0.612 | -0.612 | -0.612 |
| *L. communis* (size-calibrated) | K1 | -0.866 | -0.866 | -0.866 |
| *L. communis* (size-calibrated) | K2 | -0.618 | -0.618 | -0.618 |
| *L. communis* (size-calibrated) | K3 | -0.717 | -0.717 | -0.717 |
| *L. communis* (size-calibrated) | K4 | -0.449 | -0.449 | -0.449 |
| *L. communis* (size-calibrated) | K5 | -0.441 | -0.441 | -0.441 |
| *L. communis* (size-calibrated) | K6 | -0.674 | -0.674 | -0.674 |
| *L. communis* (size-calibrated) | K7 | -0.894 | -0.894 | -0.894 |
| *L. communis* (size-calibrated) | K8 | 0.894 | 0.894 | 0.894 |
| *L. communis* (size-calibrated) | K9 | 0.866 | 0.866 | 0.866 |
| *L. communis* (size-calibrated) | K10 | 0.775 | 0.775 | 0.775 |
| *L. communis* (second series) | K1 | -0.949 | -0.949 | -0.949 |
| *L. communis* (second series) | K2 | -0.949 | -0.949 | -0.949 |
| *L. communis* (second series) | K3 | -0.945 | -0.945 | -0.945 |
| *L. communis* (second series) | K4 | -0.894 | -0.866 | -0.866 |
| *L. communis* (second series) | K5 | -0.778 | -0.778 | -0.778 |

| Series | Node | 10 | 20 | 40 |
|:---|---:|---:|---:|---:|
| *L. communis* (second series) | K6 | -0.894 | -0.894 | -0.894 |
| *L. communis* (second series) | K7 | -0.866 | -0.866 | -0.866 |
| *L. communis* (second series) | K8 | 0.866 | 0.866 | 0.866 |
| *L. communis* (second series) | K9 | 1.000 | 1.000 | 1.000 |
| *L. communis* (second series) | K10 | 0.775 | 0.775 | 0.775 |

Negative correlations occurred at 23 of 31 nodes for each harmonic resolution (9/11, 7/10 and 7/10 in the three series).

#### S1.6. Environmental modulation in *Mycelis muralis*

The four series were brought to a common approximate geometrical scale using the linear factors 1.000, 0.854, 0.935 and 0.838 (light, nutrient-rich; light, nutrient-poor; shade, nutrient-rich; shade, nutrient-poor, respectively). Common maximum normalization was then applied to each tendency across all four series (Section 9.4). The centroid order was St → Sp → Df → Pt in all four series (Section 3.4). Integrated Size and Form were calculated over normalized nodal position as described in Section 9.5.

**Table S7.** Centroids of the four formative tendencies under different growth conditions (Fig. 9).

| Growth condition | St | Sp | Df | Pt |
|:---|---:|---:|---:|---:|
| Light, nutrient-rich | 0.309 | 0.464 | 0.470 | 0.551 |
| Light, nutrient-poor | 0.255 | 0.368 | 0.394 | 0.539 |
| Shade, nutrient-rich | 0.354 | 0.452 | 0.474 | 0.587 |
| Shade, nutrient-poor | 0.435 | 0.463 | 0.513 | 0.593 |

**Table S8.** Integrated expression of Size and Form over normalized nodal position (Fig. 10e).

| Growth condition | Integrated Size | Integrated Form |
|:---|---:|---:|
| Light, nutrient-rich | 0.3861 | 0.7249 |
| Light, nutrient-poor | 0.2759 | 0.6256 |
| Shade, nutrient-rich | 0.5325 | 0.5638 |
| Shade, nutrient-poor | 0.4606 | 0.5470 |

The integrals were evaluated by the trapezoidal rule, equivalent to exact integration of the piecewise linear profiles.

### S2. Mathematical Specification of the W-Curve Field

#### S2.1. Morphological state space

The size-independent morphometric vector is

$$\boldsymbol{B} = (l/L, \sqrt{A}/L, Df, Pt),$$

with subsequent componentwise normalization for morphometric comparisons. The radial coordinate $r$ represents leaf size and the angular coordinate $\varphi$ represents position in the common form order. The model assumes $\boldsymbol{B}(r, \varphi) = \boldsymbol{B}(\varphi)$; rays of constant angle are isoform rays.

#### S2.2. Angular arrangement of mature leaf states

For $N$ leaves, $u_i = (i - 1)/(N - 1)$ and

$$U_i = U_{\min} + (U_{\max} - U_{\min})u_i, \qquad \varphi_{a,i} = \pi(1 - U_i).$$

The angular interval is $\pi(U_{\max} - U_{\min})/(N - 1)$. The complete ideal field occupies $U \in [0,1]$.

#### S2.3. Mature leaf trajectory

The adopted radial law is

$$R(U) = R_0 \exp(\beta U - \gamma U^2), \qquad \beta = 1.5, \quad \gamma = 3.$$

Its relative radial change is $d\ln R/dU = \beta - 2\gamma U$. The maximum occurs at $U = \beta/(2\gamma) = 0.25$. The parameters $R_0, U_{\min}, U_{\max}$ specify an empirical section of the common field. A logarithmic spiral and a semicircle are obtained in the special cases $\gamma = 0$ and $\beta = \gamma = 0$, respectively.

#### S2.4. Ontogenetic trajectories

Assuming a constant ratio of angular form transformation to relative size increase within each leaf trajectory,

$$\frac{d\varphi}{d\ln r} = c_i,$$

the ontogenetic trajectory is given by

$$\varphi_i(r) = \varphi_{j,i} + c_i \ln\left(\frac{r}{r_j}\right),$$

with

$$c_i = \frac{\varphi_{a,i} - \varphi_{j,i}}{\ln(R_i/r_j)}.$$

Introducing the normalized logarithmic size coordinate

$$v = \frac{\ln(r/r_j)}{\ln(R_i/r_j)}$$

allows the ontogenetic trajectories to be expressed parametrically as

$$r_i(v) = r_j\left(\frac{R_i}{r_j}\right)^v,$$

$$\varphi_i(v) = \varphi_{j,i} + v(\varphi_{a,i} - \varphi_{j,i}),$$

where $v \in [0,1]$.

The parameter $v$ represents relative progression along the logarithmic size coordinate and should not be interpreted as normalized chronological developmental time.

Here $R_i = R(U_i)$ and the common juvenile angle is $\varphi_{j,i} = \varphi_j = -0.25$ rad in the implemented field. The juvenile radius is positive and smaller than the mature radii.

#### S2.5. Corresponding form states

Corresponding form states on different ontogenetic trajectories are represented by their intersections with a common isoform ray at angular position $\varphi_m$.

For trajectory $i$, the corresponding developmental coordinate is

$$v_{i,m} = \frac{\varphi_m - \varphi_{j,i}}{\varphi_{a,i} - \varphi_{j,i}}.$$

An intersection belongs to the modeled ontogenetic trajectory if $0 \leq v_{i,m} \leq 1$.

The radial coordinates of corresponding form states may differ, whereas their size-independent morphometric representations are identical within the model.

#### S2.6. Generalization to variable juvenile form states

If juvenile form states vary with nodal position, the angular extent is $\Delta\varphi(u) = \varphi_a(u) - \varphi_j(u)$. The progressive reduction of ontogenetic form transformation is maintained when

$$\frac{d\Delta\varphi}{du} = \frac{d\varphi_a}{du} - \frac{d\varphi_j}{du} < 0.$$

Inverse directionality additionally requires the ontogenetic trajectories to traverse the common form order monotonically in the direction opposite to mature leaf succession.

### S3. Empirical Evaluation of the W-Curve Field

#### S3.1. Datasets and model parameterization

The evaluation comprises 102 states at eleven nodes of *L. sativum* and 52 states at ten nodes of *L. communis*. The intermediate subsets exclude the earliest and mature state of each leaf (80 and 32 states). The juvenile radius is the geometric mean of the earliest measured leaf sizes. The juvenile angle is fixed at −0.25 rad. The mature size parameters are estimated from mature sizes alone by minimizing squared residuals in logarithmic size, subject to $0 \leq U_{\min} < U_{\max} \leq 1$. No intermediate developmental states are used to fit the trajectories.

Eleven mature size records in the *L. communis* dataset were brought into agreement with the size-landmark calibration (documented in lapsana_size_sizeL_fix.csv).

**Table S9.** Fitted parameters of the common ideal field. $R_0 = \exp(\alpha)$. Radii are in the units of the calibrated size dataset.

| Species | $\alpha$ | $U_{\min}$ | $U_{\max}$ | $r_j$ | Angular span (°) |
| --- | --- | --- | --- | --- | --- |
| *L. sativum* | 4.8376 | 0.2908 | 0.8603 | 3.3500 | 102.52 |
| *L. communis* | 5.0135 | 0.0000 | 0.7844 | 3.3908 | 141.20 |

#### S3.2. Construction of the reference form order

For each ontogenetic series, the reference form order was constructed from the normalized, size-independent morphometric vectors of the mature leaf states and the mean juvenile form state.

The mature reference states were assigned angular positions according to S2.2. The juvenile reference state was assigned an angular position within the juvenile region of the field.

Between successive reference states, the four components of the morphometric vector were interpolated linearly:

$$\boldsymbol{B}(\varphi) = (1 - \lambda)\boldsymbol{B}_m + \lambda \boldsymbol{B}_{m+1},$$

where

$$\lambda = \frac{\varphi - \varphi_m}{\varphi_{m+1} - \varphi_m}.$$

The intermediate ontogenetic form states were not used to construct the reference curve.

Each size-independent component is divided by its maximum in the calibration dataset. The juvenile reference vector is the mean of the normalized earliest states. Interpolation is restricted to the reference polygon, with endpoint values used outside its angular range.

#### S3.3. Morphometric distances and Size–Form agreement

Two complementary morphometric distances were calculated in the normalized four-dimensional, size-independent form space.

**Distance to the common form order.** The minimum Euclidean distance between an empirical form state and the reference curve is defined as

$$d_{\text{iso}} = \min_{\varphi} \left| \boldsymbol{B}_{\text{emp}} - \boldsymbol{B}(\varphi) \right|_2.$$

For a piecewise linear reference curve, this distance can be determined by orthogonal projection onto each line segment, restricting the projection to the respective segment, and selecting the smallest resulting distance.

This measure evaluates the hypothesis of a common form order independently of the logarithmic geometry of the WCF.

**Distance to the analytically predicted form state.** For an empirical developmental state of leaf $i$ with measured size $L_{\text{emp}}$, its predicted angular position is calculated as

$$\hat{\varphi}_i = \varphi_{j,i} + \frac{\varphi_{a,i} - \varphi_{j,i}}{\ln(R_i/r_j)} \ln\left(\frac{L_{\text{emp}}}{r_j}\right).$$

The corresponding predicted morphometric vector is

$$\boldsymbol{B}_{\text{pred}} = \boldsymbol{B}(\hat{\varphi}_i).$$

The morphometric deviation from the analytical WCF is then

$$d_{\text{WCF}} = \left|\boldsymbol{B}_{\text{emp}} - \boldsymbol{B}_{\text{pred}}\right|_2.$$

Provided that the predicted form state belongs to the same reference curve used to calculate the minimum distance, the following relationship necessarily holds:

$$d_{\text{iso}} \leq d_{\text{WCF}}.$$

The root mean square deviation (RMSE) is calculated as

$$\text{RMSE} = \sqrt{\frac{1}{M} \sum_{j=1}^{M} d_j^2},$$

where $M$ denotes the number of developmental states included in the evaluation.

**Mean absolute morphometric deviation.** For ease of interpretation and comparison between species, overall morphometric agreement was additionally quantified as the mean absolute deviation of the four normalized, size-independent morphometric components from their analytically predicted values, expressed as a percentage of their normalized range:

$$E_{\text{WCF}} = \frac{100}{4M} \sum_{j=1}^{M} \sum_{q=1}^{4} \left|B_{\text{emp},jq} - B_{\text{pred},jq}\right|.$$

All developmental states, including juvenile and mature states, were included in this measure to characterize the overall agreement between the empirical developmental field and its analytical representation. Since the juvenile and mature reference states contribute to model construction, this measure characterizes descriptive model agreement rather than independent predictive accuracy.

**Relative expression of Size and Form.**

In addition to the four-dimensional morphometric comparison, the empirical and predicted relative expression of Size and Form was evaluated using

$$a = \frac{S}{S + F},$$

where

$$S = \frac{St + Sp}{2}, \qquad F = \frac{Df + Pt}{2}.$$

For Size–Form evaluation, the first two size-independent components are restored to linear size measures using the measured radial size, and each tendency is normalized using its size-dependent reference maximum. The dimensionless Df and Pt components are not multiplied by radius. The same calibration factors are used for empirical and predicted states.

The correspondence between empirical and predicted values of $a$ was quantified by the mean absolute deviation

$$\mathrm{MAE}_a = \frac{1}{M} \sum_{j=1}^{M} | a_{\mathrm{emp},j} - a_{\mathrm{pred},j} |.$$

In Fig. 13, empirical values of $a$ determine the colours of the circles, whereas predicted values determine the colours of the analytical trajectories.

#### S3.4. Treatment of states outside the radial model domain

All measured states are retained in the numerical evaluation. The logarithmic angular prediction is extrapolated outside the radial interval, with the reference form interpolation bounded by its endpoints. For visualization in Fig. 13 only, states above the predicted mature radius are placed at the mature endpoint and marked with dark outlines. States below the juvenile reference radius retain their measured radial positions.

#### S3.5. Quantitative results

**Table S10.** Full calibration and leave-one-node-out (LONO) evaluation of the common ideal field. MAE is the mean absolute deviation of the four normalized morphometric components, in percent; MAE(a) is expressed in percentage points.

| Species | Evaluation | Subset | N | RMSE iso | RMSE WCF | MAE (%) | MAE(a) (pp) |
|---|---|---|---:|---:|---:|---:|---:|
| *L. sativum* | full | all | 102 | 0.187 | 0.372 | 12.0 | 3.0 |
| *L. sativum* | full | intermediate | 80 | 0.210 | 0.419 | 15.0 | 3.7 |
| *L. sativum* | LONO | all | 102 | 0.201 | 0.381 | 12.8 | 3.3 |
| *L. sativum* | LONO | intermediate | 80 | 0.223 | 0.426 | 15.3 | 3.7 |
| *L. communis* | full | all | 52 | 0.166 | 0.371 | 12.7 | 4.9 |
| *L. communis* | full | intermediate | 32 | 0.190 | 0.447 | 16.6 | 6.2 |
| *L. communis* | LONO | all | 52 | 0.198 | 0.397 | 14.3 | 6.1 |
| *L. communis* | LONO | intermediate | 32 | 0.204 | 0.460 | 17.2 | 6.9 |

#### S3.6. Leave-one-node-out cross-validation

All states of one leaf are excluded in each iteration. Normalization factors, juvenile reference state, mature reference polygon and fitted radial parameters are recalculated from the remaining leaves. Original nodal coordinates are retained. The held-out trajectory is evaluated with these parameters, using endpoint interpolation where necessary. Errors are pooled across held-out states (Table S10). This procedure tests generalization across nodes within a plant, not across independent plants.

#### S3.7. Comparison of alternative radial models

Three models were compared: I, $\ln R = \alpha + bu$; II, $\ln R = \alpha + bu + cu^2$; III, $\ln R = \alpha + 1.5U - 3U^2$, with $U = U_{\min} + (U_{\max} - U_{\min})u$. Models I and II use the complete semicircular angular range; model III uses the corresponding section of the ideal field. The reference polygon in morphometric space is unchanged, so $d_{\text{iso}}$ is identical across models.

**Table S11.** Comparison of models, all developmental states, full calibration.

| Species | Model | RMSE<br>ln mature size | RMSE<br>WCF | Morphometric<br>MAE (%) | MAE(a)<br>(pp) |
| --- | --- | ---: | ---: | ---: | ---: |
| *L. sativum* | I | 0.0963 | 0.342 | 11.2 | 2.4 |
| *L. sativum* | II | 0.0435 | 0.345 | 11.3 | 2.5 |
| *L. sativum* | III | 0.0435 | 0.372 | 12.0 | 3.0 |
| *L. communis* | I | 0.3365 | 0.442 | 14.5 | 4.6 |
| *L. communis* | II | 0.2317 | 0.450 | 14.8 | 4.7 |
| *L. communis* | III | 0.2467 | 0.371 | 12.7 | 4.9 |

Model III is used in the main text because it represents both species as sections of one common ideal field rather than assigning separate radial laws to them.

#### S3.8. Equidistant versus morphometric angular spacing

An alternative angular parameterization assigned intervals proportional to the Euclidean morphometric distances between successive mature forms. The radial model parameters were refitted for each angular parameterization.

**Table S12.** Comparison of equidistant and morphometric angular spacing for both species, including all developmental states.

| Species | Angular spacing | RMSE<br>ln mature size | RMSE<br>WCF | Morphometric<br>MAE (%) |
| --- | --- | --- | --- | --- |
| *L. sativum* | Equidistant | 0.0435 | 0.3734 | 12.03 |
| *L. sativum* | Morphometric | 0.0882 | 0.3713 | 12.15 |
| *L. communis* | Equidistant | 0.2467 | 0.3715 | 12.73 |
| *L. communis* | Morphometric | 0.2441 | 0.3620 | 12.53 |

Morphometric spacing yielded only marginal improvements in WCF RMSE, with no consistent improvement across the other measures of model agreement. Equal angular intervals were therefore retained as the simpler analytical representation of the common form order (Section 4.3).

### S4. Generative Reconstruction of Leaf Metamorphosis

#### S4.1. Analytical profiles of the formative tendencies

The generative form coordinate is $q = \text{clip}(1 - \varphi/\pi, 0,1)$. For adjustable horizontal positions $p_X$, the unnormalized functions are

$$
\begin{aligned}
f_{St}(q) &= [1 + \exp(9(q - p_{St}))]^{-1}, \\
f_{Sp}(q) &= \exp[-((q - p_{Sp})/0.43)^2], \\
f_{Df}(q) &= \exp[-((q - p_{Df})/0.18)^2], \\
f_{Pt}(q) &= [1 + \exp(-14(q - p_{Pt}))]^{-1}.
\end{aligned}
$$

Each function is divided by its maximum on [0,1] and multiplied by an independently adjustable amplitude. The Size–Form bias $b \in [0,1]$ multiplies St and Sp by $0.25 + 1.5b$, and Df and Pt by $1.75 - 1.5b$. The default positions are (0, 0.24, 0.50, 1), all amplitudes are 1, and $b = 0.5$. The default mature interval is [0,1] with eleven nodes.

#### S4.2. Mathematical construction of leaf outlines

Let $(s_t, s_p, d, p)$ denote the nonnegative generative amplitudes, and $H$ the reference scale in pixels. Define $e = \text{clip}(\max(s_t, s_p, p)/0.08,0,1)$. The petiole and nominal blade heights are

$$h_t = 0.80Hs_t, \qquad h_b = H[0.10e + 0.90\max(s_p, 0.30p)].$$

The contour is constructed symmetrically about a straight median axis. For a longitudinal blade parameter $t \in [0,1]$, put $z = 0.28 + 0.72t$. The half-width is

$$w(z) = \max(w_t(z), w_b(z)m_d(z))m_p(z).$$

The basal width and spreading envelope are

$$w_t(z) = 0.006[1 - \tanh((z - 0.28)/0.04)],$$

$$w_b(z) = W\,g(z)[(1 - \eta)G(z)M(z) + \eta\sqrt{4t(1 - t)}],$$

where $W = \max(0,0.10e + 0.55s_p(1 - 0.48p))$, $g(z) = [1 + \tanh((z - 0.28)/0.04)]/2$, $G(z) = \exp[-((z - z_*)/\sigma)^2]$, and $M(z)$ is a piecewise linear taper from basal coefficient $m_b$ at zero to 1 at $z_*$ and to apical coefficient $m_a$ at one. The taper is clipped to [0,1]. The blending factor is $\eta = J(\text{clip}((m_a - 0.86)/0.09,0,1))$, where $J(x) = x^2(3 - 2x)$.

The envelope parameters $z_*, \sigma, m_a, m_b$ and pointing parameters $P, k$ are determined by the clipped affine expressions and smooth interpolations in leafParams of the accompanying simulator source. These specify rounded, lanceolate, narrow and needle-like regimes as pointing increases. Differentiating does not enter the envelope parameter calculation.

**Marginal differentiation.** Define $J_{a,b}(x) = J(\text{clip}((x - a)/(b - a),0,1))$. The continuous notch count and depth are

$$n_d = 7dJ_{0,0.08}(d), \qquad D = \text{clip}(0.18 + 0.78d, 0,0.96)J_{0,0.08}(d).$$

For $n_d > 0$, set $m = \max(\lceil n_d \rceil - 1, 0)$, $z_l = 0.28 + 0.08(0.72)$, $z_h = 0.28 + 0.90(0.72)$ and $h = 0.46(z_h - z_l)/(m + 1)$. For $i = 0, \ldots, m$, the notch centre is

$$z_i = z_l + (z_h - z_l)\mathrm{clip}((1 - c)t_i + ct_i', 0, 1),$$

where $c = J_{2.2,3.2}(n_d)$, $t_i = (i + 0.5)/\max(n_d, 1)$ and $t_i' = [i/\max(n_d - 1, 1)]^{1.35}$. With $B(x) = (1 + \cos(\pi x))/2$ for $0 \leq x < 1$ and zero otherwise,

$$m_d(z) = 1 - \max_i\{D\mathrm{clip}(n_d - i, 0, 1)B(|z - z_i|/\max(h, 0.001))\}.$$

For zero differentiation, $m_d = 1$. Between notches the spreading envelope is retained.

**Pointing.** The pointing multiplier is

$$m_p(z) = \mathrm{clip}(1 - P[1 - \exp(-((z - z_*)k)^2)], 0, 1).$$

Pointing also modifies the envelope parameters. The operations are independently adjustable but their morphological effects interact.

**Contour assembly.** The half-contour begins with points $(0.012H/1.65, 0)$ and $(0.012H/1.65, -h_t)$. Blade samples are

$$(x(t), y(t)) = (h_b w(0.28 + 0.72t)/1.65, -h_t - th_b).$$

The tip is closed by extending the final half-contour toward the axis in units of the last longitudinal sampling step. If the final normalized half-width is at most one, the final point is placed on the axis. Otherwise the normalized width is continued with a nonpositive first difference and a second difference clipped to [−2.2,−0.45], until it intersects the axis (linear interpolation at the crossing). The implementation limits the extension to 64 steps. The other half is obtained by reflection and the basal segment closes the polygon. The complete parameter mappings and numerical implementation are specified in Metamorphosis_Simulator_7_3.html (leafParams, wSpread, wDiffMask, wPointing, contourPoints).

#### S4.3. Integration into the W-curve field

The amplitudes are functions of angle alone. The reference scale is $H = 102r/R_{\mathrm{peak}}$ in the displayed field, where $R_{\mathrm{peak}} = \exp(0.1875)$ for $R_0 = 1$. The simulator uses $r_j = 3.35/\exp(4.8375964434)$ and $\varphi_j = -0.25$ rad. The contour coordinates, including the tip closure, scale linearly with $H$ for fixed amplitudes. Thus contours on a common isoform ray are geometrically similar. The maximum numerical discrepancy between radius-normalized corresponding displayed contours was $8.79 \times 10^{-14}$ (55 pairs, 80 blade sampling intervals).

The radial coordinate determines the reference scale, not the final contour length, which also depends on the formative amplitudes. For colour coding, St and Sp amplitudes are multiplied by radius, Df and Pt are not. Each component is divided by its fixed reference maximum over the default mature trajectory (2001 samples); $a = S/(S + F)$ is then calculated as in Section 9.4.

#### S4.4. Morphometric evaluation of generated leaf forms

The default simulator was sampled at 101 equally spaced mature form coordinates and 101 equally spaced logarithmic developmental coordinates per node. Contours included the tip closure and used 600 blade sampling intervals. The mature series was generated at a fixed reference scale of 400 px. The known straight median axis and known petiole boundary were used for measurement. Stemming was obtained from the boundary fraction and axis length; spreading from the square root of the full silhouette area; differentiating and pointing from the same descriptors as in Section 9.3. The adult analysis was performed both in linear size units and using the size-independent ratios. For ontogeny, the ratios $l/L$ and $\sqrt{A}/L$ were multiplied by the analytical radius; Df and Pt were evaluated at a common reference scale of 400 px. This latter convention avoids changes in numerical apical-angle measurement due solely to scale. For both mature and ontogenetic generated profiles, centroids were calculated using the piecewise linear integral in S1.2, rather than the discrete estimator used for the sparsely sampled empirical ontogenetic series. The ontogenetic coordinate is logarithmic size progression, not chronological time.

**Table S13.** Centroids of the generated mature leaf series.

| Profile | St | Sp | Df | Pt |
|---|---:|---:|---:|---:|
| Prescribed amplitudes | 0.132 | 0.347 | 0.500 | 0.915 |
| Measured linear size representation | 0.132 | 0.329 | 0.494 | 0.780 |
| Measured size-independent representation | 0.159 | 0.454 | 0.494 | 0.780 |

**Table S14.** Ontogenetic centroids of prescribed profiles (St and Sp weighted by radius) and measured generated contours.

| Node | Profile | St | Sp | Df | Pt |
|---|---|---:|---:|---:|---:|
| K1 | Prescribed | 0.912 | 0.798 | 0.537 | 0.101 |
| K1 | Measured | 0.900 | 0.752 | 0.538 | 0.229 |
| K2 | Prescribed | 0.914 | 0.817 | 0.591 | 0.111 |
| K2 | Measured | 0.902 | 0.779 | 0.581 | 0.238 |
| K3 | Prescribed | 0.912 | 0.831 | 0.655 | 0.124 |
| K3 | Measured | 0.898 | 0.793 | 0.639 | 0.253 |
| K4 | Prescribed | 0.906 | 0.839 | 0.723 | 0.140 |
| K4 | Measured | 0.888 | 0.796 | 0.710 | 0.275 |
| K5 | Prescribed | 0.898 | 0.843 | 0.783 | 0.160 |
| K5 | Measured | 0.874 | 0.789 | 0.775 | 0.303 |
| K6 | Prescribed | 0.887 | 0.842 | 0.825 | 0.187 |
| K6 | Measured | 0.858 | 0.782 | 0.799 | 0.342 |
| K7 | Prescribed | 0.871 | 0.836 | 0.848 | 0.224 |
| K7 | Measured | 0.841 | 0.779 | 0.722 | 0.390 |
| K8 | Prescribed | 0.849 | 0.823 | 0.855 | 0.276 |
| K8 | Measured | 0.827 | 0.770 | 0.571 | 0.440 |
| K9 | Prescribed | 0.816 | 0.798 | 0.842 | 0.346 |

| Node | Profile | St | Sp | Df | Pt |
| --- | --- | ---: | ---: | ---: | ---: |
| K9 | Measured | 0.818 | 0.737 | 0.558 | 0.492 |
| K10 | Prescribed | 0.761 | 0.752 | 0.759 | 0.432 |
| K10 | Measured | 0.798 | 0.703 | 0.583 | 0.498 |
| K11 | Prescribed | 0.665 | 0.665 | 0.500 | 0.500 |
| K11 | Measured | 0.665 | 0.665 | 0.500 | 0.500 |

The measured adult order is St → Sp → Df → Pt. The inverse order occurs in nine of ten form-changing ontogenetic trajectories; at K6, Sp precedes Df. K11 has constant generative form coordinates and is excluded from this count. No empirical centroid values were used as targets in the contour construction.

#### S4.5. Computational implementation

Figure 14 and the evaluation use simulator version 7.3 (Metamorphosis_Simulator_7_3.html; SHA-256 5cc76f57cb4d451a7d3243c16266699b895225595ef645ccc0ad4dd06ab6320e). The interactive implementation is available at https://leafsimulator.netlify.app/. The evaluation files are fig14_7_3/adult_measurements.csv, fig14_7_3/ontogeny_measurements.csv and fig14_7_3/centroids.csv.

#### S5. Data, Source Code, and Reproducibility

The accompanying data and analysis code document the digitized leaf outlines, morphometric measurements, size calibration, centroid and Fourier analyses, analytical field construction, empirical model evaluation and generation of leaf contours. The model comparison and fitted parameters are recorded in the final ideal_field_empirical_comparison and ideal_field_empirical_parameters CSV exports; the Fourier node-level results are recorded in Fourier_neu_Knoten.csv. The figure scripts include wcf_fig12_ideal_variant_A.py and wcf_fig13_modelIII_ideal_overlay.py. The simulator source and the measurement exports specified in S4.5 document the generative evaluation.
